# Integrating Pollen Ultrastructure, Morphometric Analysis, and Machine Learning for Species-Level Classification of California Oaks (*Quercus*)

**DOI:** 10.64898/2026.12.03.771005

**Authors:** Shih-Yi Hsiung

## Abstract

Quercus pollen is an important indicator of warm climatic conditions in paleopalynological studies, but species-level identification using light microscopy (LM) remains challenging because of its morphological similarity among taxa. In this study, the pollen morphology of 23 modern California Quercus species was investigated using light microscopy (LM) and scanning electron microscopy (SEM). Pollen samples were collected from living trees at the University of California Botanical Garden at Berkeley, the University and Jepson Herbaria, and Tilden Regional Park. A total of 710 pollen grains were measured by LM and 60 SEM images were analyzed to characterize pollen ultrastructure. Morphometric measurements included the equatorial axis, polar axis, P/E ratio, and polar area index (p/D).

Significant differences in pollen size and shape were detected among 20 *Quercus* species (excluding hybrid taxa, *Chrysolepis chrysophylla*, and *Notholithocarpus densiflorus*), among the three *Quercus* sections, and between evergreen and deciduous oaks. Moran’s I analyses revealed significant phylogenetic signals for pollen length in polar view and for the distance between two colpi within the *Lobatae* section. SEM observations identified four principal exine ornamentation patterns: psilate-verrucate, verrucate, verrucate–scabrate, and psilate-scabrate, with irregularly distributed scabrate ornamentation being the predominant pattern among California *Quercus* species.

Machine learning models, including logistic regression (LR), linear discriminant analysis (LDA), XGBoost (XGB), support vector machine (SVM), and random forest (RF), were applied to classify pollen morphology at the species, phylogenetic group, and evergreen/deciduous levels. Species-level classification achieved AUC values of 0.896-0.934, phylogenetic-group classification achieved AUC values of 0.813-0.938, and evergreen/deciduous classification achieved AUC values of 0.650-0.843. Class imbalance limited overall classification accuracy, although oversampling methods, particularly SMOTE, moderately improved model performance. These results demonstrate that quantitative pollen morphology combined with machine learning provides a promising framework for species-level classification and phylogenetic interpretation of modern California *Quercus* pollen, while highlighting the need for larger and more balanced datasets to improve predictive performance.

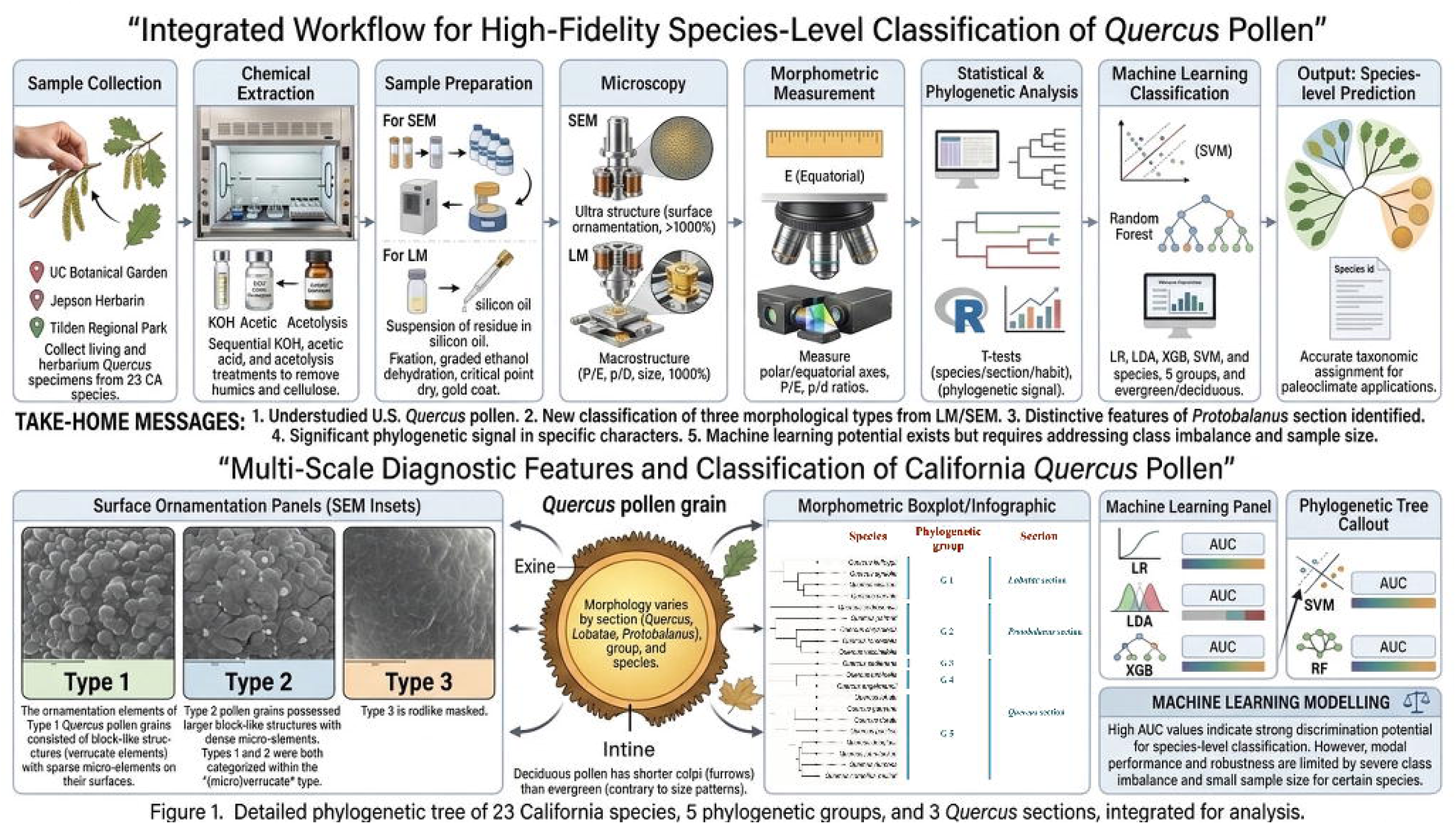

## Introduction

*Quercus* (oak) pollen occurs at high frequencies in Pleistocene and Holocene sediments throughout the United States. In paleopalynological studies, palynologists have traditionally regarded the composite pollen type “*Quercus”* as an indicator of warm climatic conditions, whereas the morphologically indistinguishable *Pinus* pollen type has been used as an indicator of cooler conditions. Furthermore, studies of modern oaks have demonstrated correlations among *Quercus* pollen production, drought, and temperature (Adam, 1988; Mensing, 2017). For example, a study conducted in the Derby area of the United Kingdom showed that the mean percentage of *Quercus* pollen increased concurrently with the mean daily temperature in May between 1970 and 1997 (Corden and Millington, 1999). Similarly, Shuman et al. (2002) reported a positive correlation between mean July temperature and *Quercus* pollen abundance in Holocene pollen records from the Midwestern United States. Numerous studies have also demonstrated that fossil *Quercus* pollen frequencies correlate with paleotemperature proxies, such as oxygen isotope records, during periods of global warming (Adam et al., 1981; Adam, 1988; Heusser, 2000; Heusser et al., 2000).

Approximately 89 species of *Quercus* occur in the United States, of which 46 are endemic (Nixon, 2002). Species identification has traditionally relied on phylogenetic analyses and foliar morphological characteristics. In most extant oak species, phenotypic classifications are generally consistent with genetic relationships. However, extensive interspecific gene flow among California *Quercus* species complicates molecular phylogenetic reconstruction. Several comprehensive studies have established the current classification and phylogenetic relationships within *Quercus* (Denk et al., 2005; Denk and Grimm, 2009; Denk and Tekleva, 2014; Hubert et al., 2014; Manos and Stanford, 2001; Hipp et al., 2014).

California is home to approximately 26 *Quercus* species, many of which are widely distributed throughout both northern and southern regions of the state. These species are classified into three sections: *Quercus* (white oaks), *Lobatae* Loudon (red or black oaks), and *Protobalanus* (Trelease) A. Camus (intermediate or golden oaks) (Hipp et al., 2014). Fossil evidence indicates that sections *Quercus* and *Lobatae* diverged at least 23-33 million years ago (Borgardt and Pigg, 1999; Daghlian and Crepet, 1983). These taxa occupy habitats that differ considerably in their climatic characteristics (Table 1; species distribution data from eJepson, 2016). For example, *Quercus kelloggii* occurs at a substantially higher mean elevation (∼4,750 ft) than *Quercus agrifolia* (∼830 ft). Accordingly, the northern distributional limit of *Q. kelloggii* extends farther north than that of *Q. agrifolia*. *Quercus sadleriana* is restricted to the Klamath Ranges, whereas *Quercus pacifica* and *Quercus tomentella* are endemic to the Channel Islands. The diversity of habitats occupied by California oak species reflects their distinct ecological tolerances. Consequently, interpreting increases in *Quercus* pollen abundance solely as evidence of warmer climatic conditions may result in oversimplified or even misleading paleoenvironmental interpretations. Therefore, identifying oak pollen at the species level would substantially improve the accuracy of pollen-based climate and environmental reconstructions.

**Table 1.**
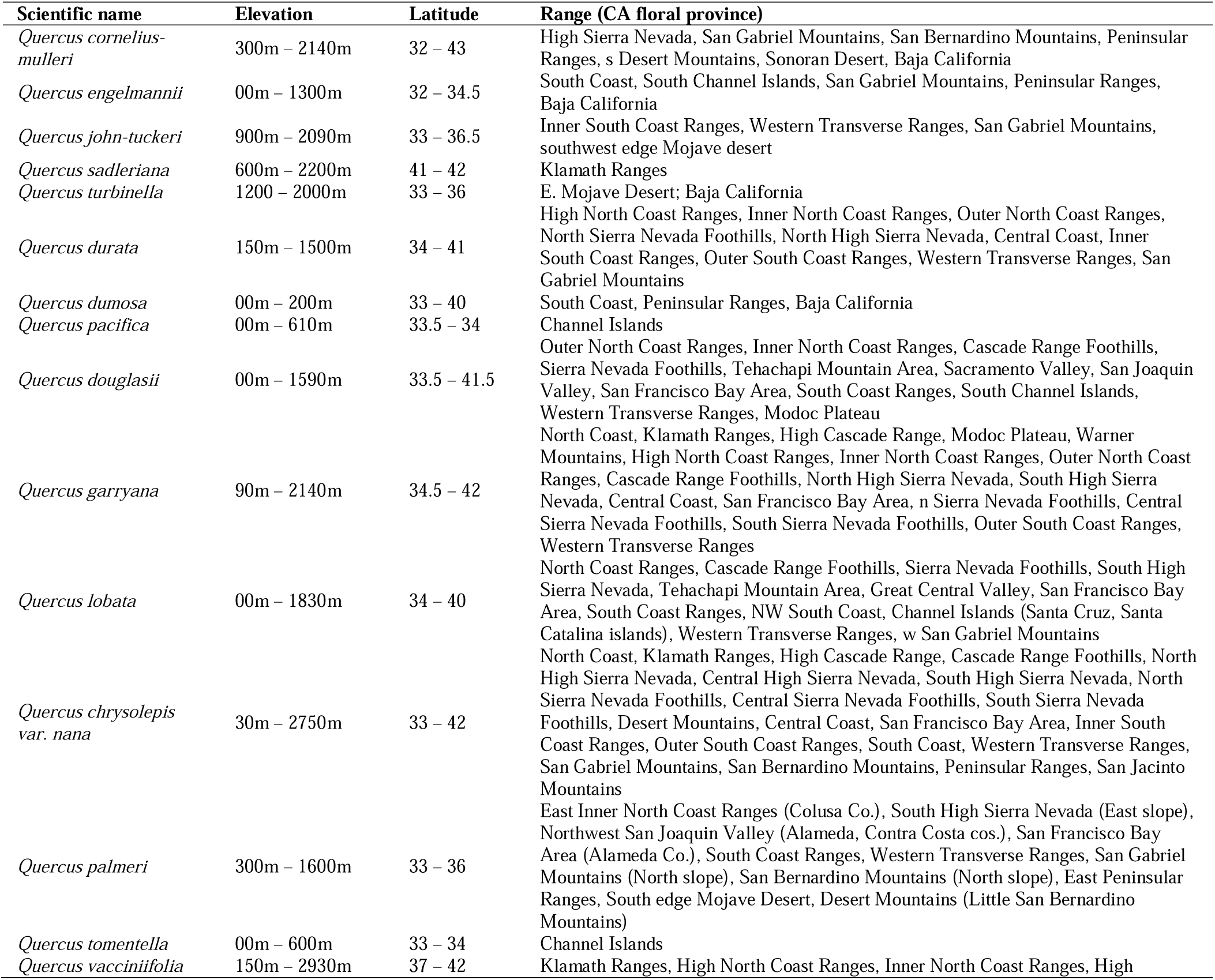
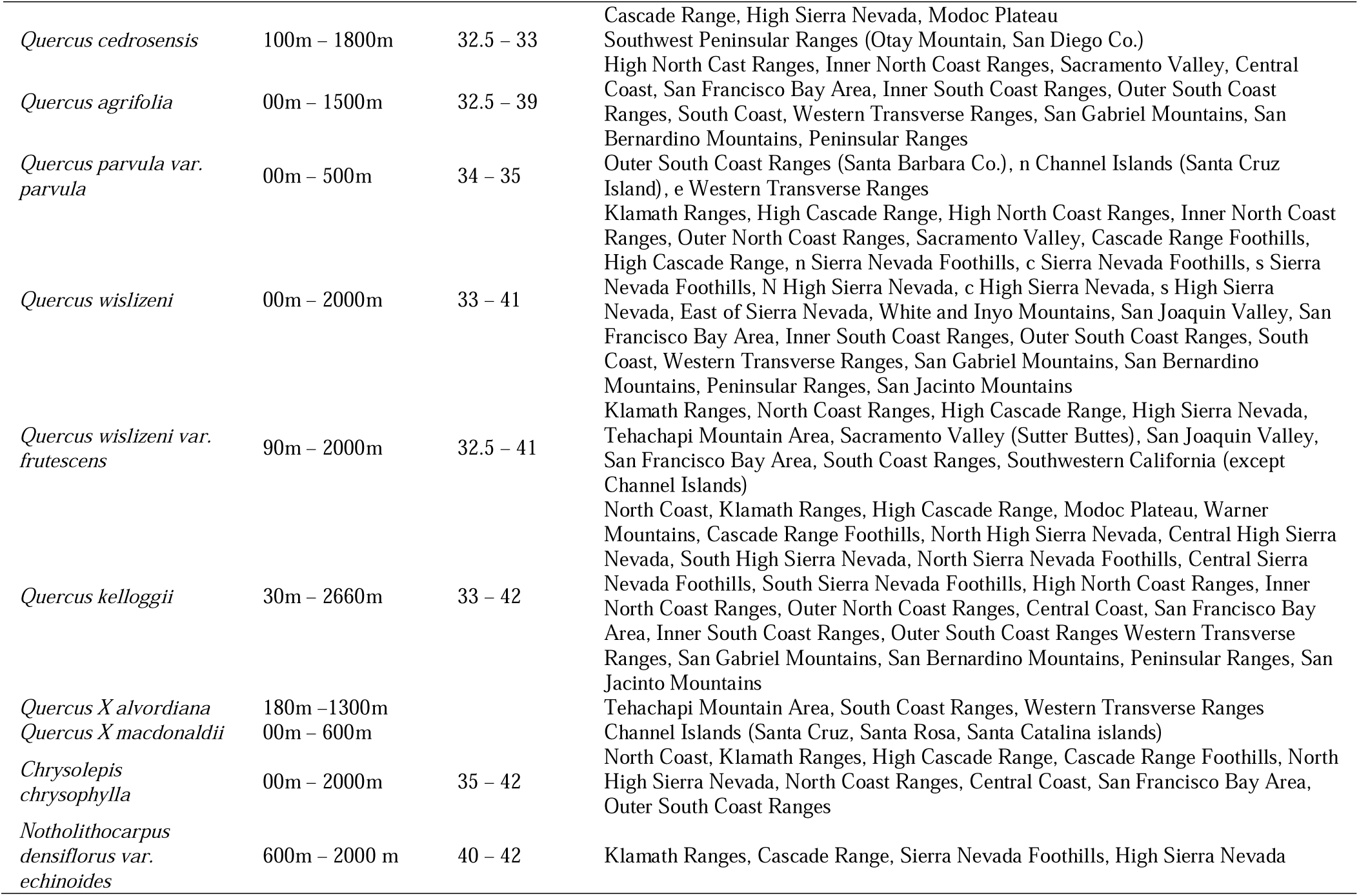
Distribution of *Quercus* species in California.

| **Scientific name** | **Elevation** | **Latitude** | **Range (CA floral province)** |
|---|---|---|---|
| *Quercus cornelius-mulleri* | 300m – 2140m | 32 – 43 | High Sierra Nevada, San Gabriel Mountains, San Bernardino Mountains, Peninsular Ranges, s Desert Mountains, Sonoran Desert, Baja California |
| *Quercus engelmannii* | 00m – 1300m | 32 – 34.5 | South Coast, South Channel Islands, San Gabriel Mountains, Peninsular Ranges, Baja California |
| *Quercus john-tuckeri* | 900m – 2090m | 33 – 36.5 | Inner South Coast Ranges, Western Transverse Ranges, San Gabriel Mountains, southwest edge Mojave desert |
| *Quercus sadleriana* | 600m – 2200m | 41 – 42 | Klamath Ranges |
| *Quercus turbinella* | 1200 – 2000m | 33 – 36 | E. Mojave Desert; Baja California |
| *Quercus durata* | 150m – 1500m | 34 – 41 | High North Coast Ranges, Inner North Coast Ranges, Outer North Coast Ranges, North Sierra Nevada Foothills, North High Sierra Nevada, Central Coast, Inner South Coast Ranges, Outer South Coast Ranges, Western Transverse Ranges, San Gabriel Mountains |
| *Quercus dumosa* | 00m – 200m | 33 – 40 | South Coast, Peninsular Ranges, Baja California |
| *Quercus pacifica* | 00m – 610m | 33.5 – 34 | Channel Islands |
| *Quercus douglasii* | 00m – 1590m | 33.5 – 41.5 | Outer North Coast Ranges, Inner North Coast Ranges, Cascade Range Foothills, Sierra Nevada Foothills, Tehachapi Mountain Area, Sacramento Valley, San Joaquin Valley, San Francisco Bay Area, South Coast Ranges, South Channel Islands, Western Transverse Ranges, Modoc Plateau |
| *Quercus garryana* | 90m – 2140m | 34.5 – 42 | North Coast, Klamath Ranges, High Cascade Range, Modoc Plateau, Warner Mountains, High North Coast Ranges, Inner North Coast Ranges, Outer North Coast Ranges, Cascade Range Foothills, North High Sierra Nevada, South High Sierra Nevada, Central Coast, San Francisco Bay Area, n Sierra Nevada Foothills, Central Sierra Nevada Foothills, South Sierra Nevada Foothills, Outer South Coast Ranges, Western Transverse Ranges |
| *Quercus lobata* | 00m – 1830m | 34 – 40 | North Coast Ranges, Cascade Range Foothills, Sierra Nevada Foothills, South High Sierra Nevada, Tehachapi Mountain Area, Great Central Valley, San Francisco Bay Area, South Coast Ranges, NW South Coast, Channel Islands (Santa Cruz, Santa Catalina islands), Western Transverse Ranges, w San Gabriel Mountains |
| *Quercus chrysolepis var. nana* | 30m – 2750m | 33 – 42 | North Coast, Klamath Ranges, High Cascade Range, Cascade Range Foothills, North High Sierra Nevada, Central High Sierra Nevada, South High Sierra Nevada, North Sierra Nevada Foothills, Central Sierra Nevada Foothills, South Sierra Nevada Foothills, Desert Mountains, Central Coast, San Francisco Bay Area, Inner South Coast Ranges, Outer South Coast Ranges, South Coast, Western Transverse Ranges, San Gabriel Mountains, San Bernardino Mountains, Peninsular Ranges, San Jacinto Mountains |
| *Quercus palmeri* | 300m – 1600m | 33 – 36 | East Inner North Coast Ranges (Colusa Co.), South High Sierra Nevada (East slope), Northwest San Joaquin Valley (Alameda, Contra Costa cos.), San Francisco Bay Area (Alameda Co.), South Coast Ranges, Western Transverse Ranges, San Gabriel Mountains (North slope), San Bernardino Mountains (North slope), East Peninsular Ranges, South edge Mojave Desert, Desert Mountains (Little San Bernardino Mountains) |
| *Quercus tomentella* | 00m – 600m | 33 – 34 | Channel Islands |
| *Quercus vacciniifolia* | 150m – 2930m | 37 – 42 | Klamath Ranges, High North Coast Ranges, Inner North Coast Ranges, High Cascade Range, High Sierra Nevada, Modoc Plateau |
| *Quercus cedrosensis* | 100m – 1800m | 32.5 – 33 | Southwest Peninsular Ranges (Otay Mountain, San Diego Co.) |
| *Quercus agrifolia* | 00m – 1500m | 32.5 – 39 | High North Cast Ranges, Inner North Coast Ranges, Sacramento Valley, Central Coast, San Francisco Bay Area, Inner South Coast Ranges, Outer South Coast Ranges, South Coast, Western Transverse Ranges, San Gabriel Mountains, San Bernardino Mountains, Peninsular Ranges |
| *Quercus parvula var. parvula* | 00m – 500m | 34 – 35 | Outer South Coast Ranges (Santa Barbara Co.), n Channel Islands (Santa Cruz Island), e Western Transverse Ranges |
| *Quercus wislizeni* | 00m – 2000m | 33 – 41 | Klamath Ranges, High Cascade Range, High North Coast Ranges, Inner North Coast Ranges, Outer North Coast Ranges, Sacramento Valley, Cascade Range Foothills, High Cascade Range, n Sierra Nevada Foothills, c Sierra Nevada Foothills, s Sierra Nevada Foothills, N High Sierra Nevada, c High Sierra Nevada, s High Sierra Nevada, East of Sierra Nevada, White and Inyo Mountains, San Joaquin Valley, San Francisco Bay Area, Inner South Coast Ranges, Outer South Coast Ranges, South Coast, Western Transverse Ranges, San Gabriel Mountains, San Bernardino Mountains, Peninsular Ranges, San Jacinto Mountains |
| *Quercus wislizeni var. frutescens* | 90m – 2000m | 32.5 – 41 | Klamath Ranges, North Coast Ranges, High Cascade Range, High Sierra Nevada, Tehachapi Mountain Area, Sacramento Valley (Sutter Buttes), San Joaquin Valley, San Francisco Bay Area, South Coast Ranges, Southwestern California (except Channel Islands) |
| *Quercus kelloggii* | 30m – 2660m | 33 – 42 | North Coast, Klamath Ranges, High Cascade Range, Modoc Plateau, Warner Mountains, Cascade Range Foothills, North High Sierra Nevada, Central High Sierra Nevada, South High Sierra Nevada, North Sierra Nevada Foothills, Central Sierra Nevada Foothills, South Sierra Nevada Foothills, High North Coast Ranges, Inner North Coast Ranges, Outer North Coast Ranges, Central Coast, San Francisco Bay Area, Inner South Coast Ranges, Outer South Coast Ranges Western Transverse Ranges, San Gabriel Mountains, San Bernardino Mountains, Peninsular Ranges, San Jacinto Mountains |
| *Quercus X alvordiana* | 180m –1300m |  | Tehachapi Mountain Area, South Coast Ranges, Western Transverse Ranges |
| *Quercus X macdonaldii* | 00m – 600m |  | Channel Islands (Santa Cruz, Santa Rosa, Santa Catalina islands) |
| *Chrysolepis chrysophylla* | 00m – 2000m | 35 – 42 | North Coast, Klamath Ranges, High Cascade Range, Cascade Range Foothills, North High Sierra Nevada, North Coast Ranges, Central Coast, San Francisco Bay Area, Outer South Coast Ranges |
| *Notholithocarpus densiflorus var. echinoides* | 600m – 2000 m | 40 – 42 | Klamath Ranges, Cascade Range, Sierra Nevada Foothills, High Sierra Nevada |

**Table 2.**
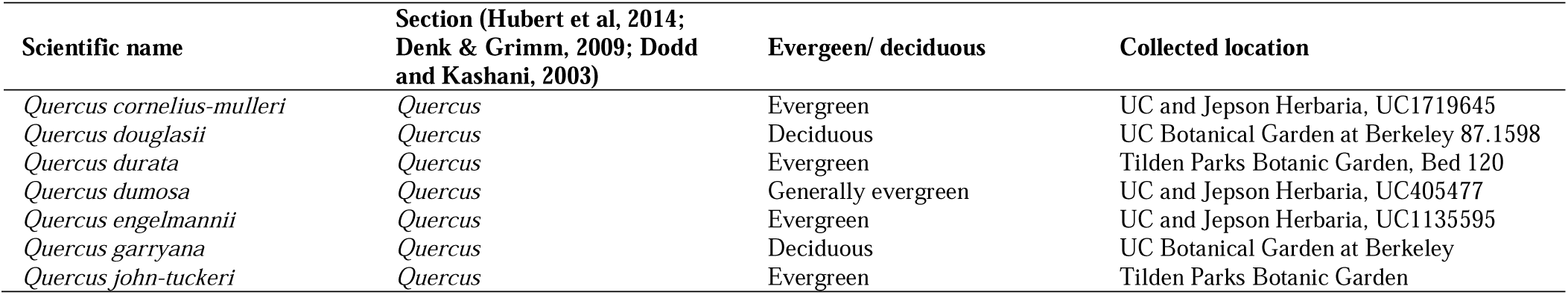
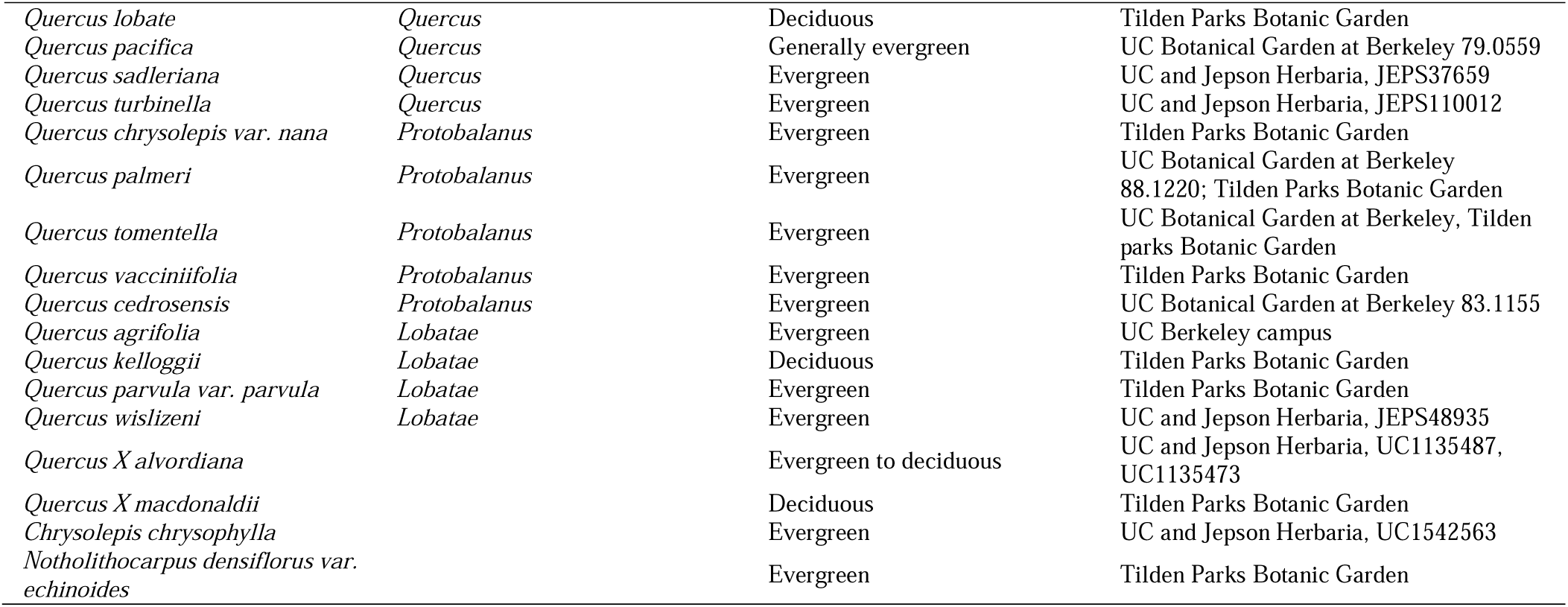
*Quercus* species investigated for this study.

Current pollen identification methods are limited by the high degree of morphological similarity among oak pollen grains observed under light microscopy (LM). The characteristic tricolporate aperture and verrucate exine ornamentation generally allow identification only to the genus *Quercus*. Jarvis et al. (1992) demonstrated that many of the morphological features distinguishing *Quercus* species are smaller than 200-250 nm, which approaches the resolution limit of conventional light microscopy. In contrast, scanning electron microscopy (SEM) provides magnifications ranging from approximately 30× to 800,000× and can achieve image resolutions as high as 0.6 nm at 30 kV (approximately 3.5 nm at 1 kV) using secondary electron imaging (UC Berkeley Electron Microscope Laboratory). Recent SEM studies of oak pollen have primarily focused on describing the general morphological characteristics of species from geographic regions outside California. Therefore, detailed SEM-based analyses of California oak pollen remain limited.

The objective of this study was to evaluate the performance of five widely used machine learning algorithms for classifying California *Quercus* species based on micromorphological exine ornamentations observed using SEM and morphological characteristics observed using LM and to report recent California *Quercus* pollen morphologies. In addition to direct pollen measurements and machine learning classification, Moran’s test was applied to evaluate phylogenetic signals within the morphological dataset.

## Materials and Methods

### Modern oak sample preparation

Modern oak pollen samples of 23 species were collected from herbarium specimens at the University and Jepson Herbaria of the University of California at Berkeley, from living plants at University of California Botanical Garden at Berkeley, and from living plants at Tilden Regional Park, Regional Parks Botanic Garden (Table 2; Figure 1).

Floral materials were removed from specimens and branches by cleaned (sterile) forceps and stored in 95 % EOTH in 5 ml bottles. For pollen extraction, we first transferred samples, smaller than 125 microns, from 5 ml bottles to 15 ml test tubes. After being rinsed in distilled water three times, samples were soaked in 10 % Potassium hydroxide (KOH) and heated for 5 minutes to remove “Humic acids”. Then, samples were washed by distilled water and treated by Acetic Acid, Glacial, to remove water. Acetolysis treatment was used to cellulose from samples. Residues were kept in distilled water for further Scanning Electron Microscopy (SEM) preparation and immersed in silicon oil for Light Microscopy (LM) after the previous process. We did not use Hydrochloric acid (HCl) in the pollen extraction because sediments in Clear Lake lack calcium carbonate components. All chemical treatments were operated in the Acid Lab at Integrative Biology at University of California, Berkeley.

### Scanning Electric Microscope (SEM) and Light Microscope (LM) measurements

Samples for the Scanning Electric Microscope (SEM) imaging were prepared in the Electron Microscope Lab at UC Berkeley. Clean samples, which were treated by chemical process mentioned above, were done fixation by 2% glutaraldehyde in 0.1 M Sodium cacodylate buffer, pH 7.2 and by 1% Osmium tetroxide in 0.1 M sodium cacodylate buffer, pH 7.2 for Post-Fix. Dehydrate was applied with 35%, 50%, 70%, 80%, 95%, and 100% EOTH. After fixation, samples were applied to Critical Point Dry. Dried samples were mounted on stubs using carbon dots and sputter coated for 20 to 25 nanometers thickness with Au. SEM imaging was applied by the machine model Hitachi S3200N SEM-EDS at University of Exeter and the model Hitachi S-5000 SEM at University of California, Berkeley. The magnification 3000X, 10000X, and 15000X were used to take images. Three images per pollen grain and 2 to 3 grains per species were taken for 23 modern oak species. A total of 190 SEM images of modern oak pollen were taken and 60 images were used to categorize exine micro-elements. The scanning electron microscope (SEM) measurements, applied on 22 *Quercus* modern species native to California and 2 modern relatives of *Quercus* lineage.

Samples for Light Microscope (LM) measurements were stored in silicon oil. Twenty to sixty grains per species were imaged by digital camera in polar views and equatorial views under LM with magnification 1000X. The light microscope (LM) measurements, applied on 710 pollen specimens (digital images), include one size measurement, polar axis and equatorial axis, and two shape measurements, P/E ratio and *p/D* ratio (Figure 2).

**Figure 1.**
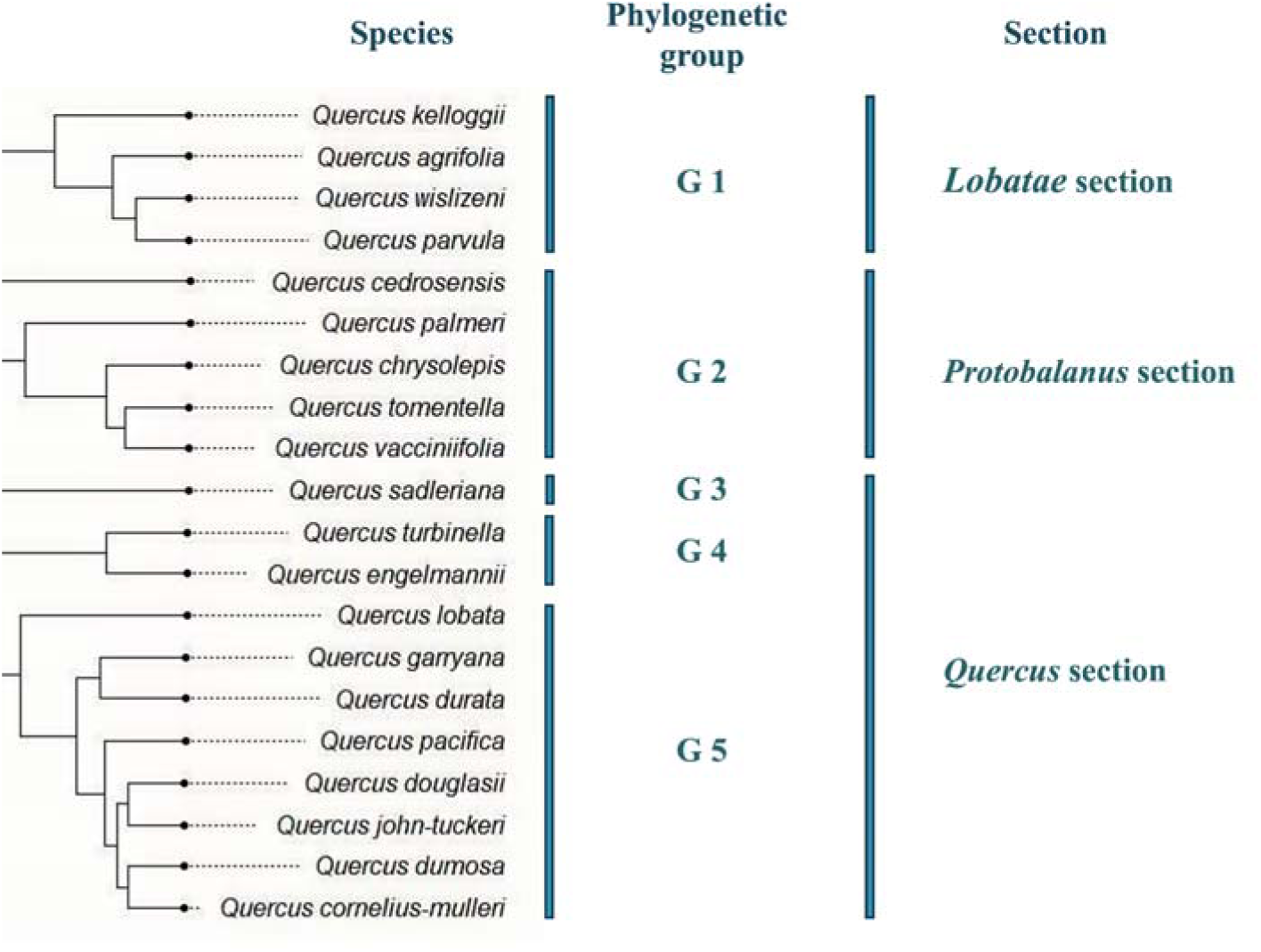
Phylogenetic tree of 23 species, 5 phylogenetic groups, and 3 *Quercus* sections, *Lobatae*, *Protobalanus*, and *Quercus* sections.

**Figure 2.**
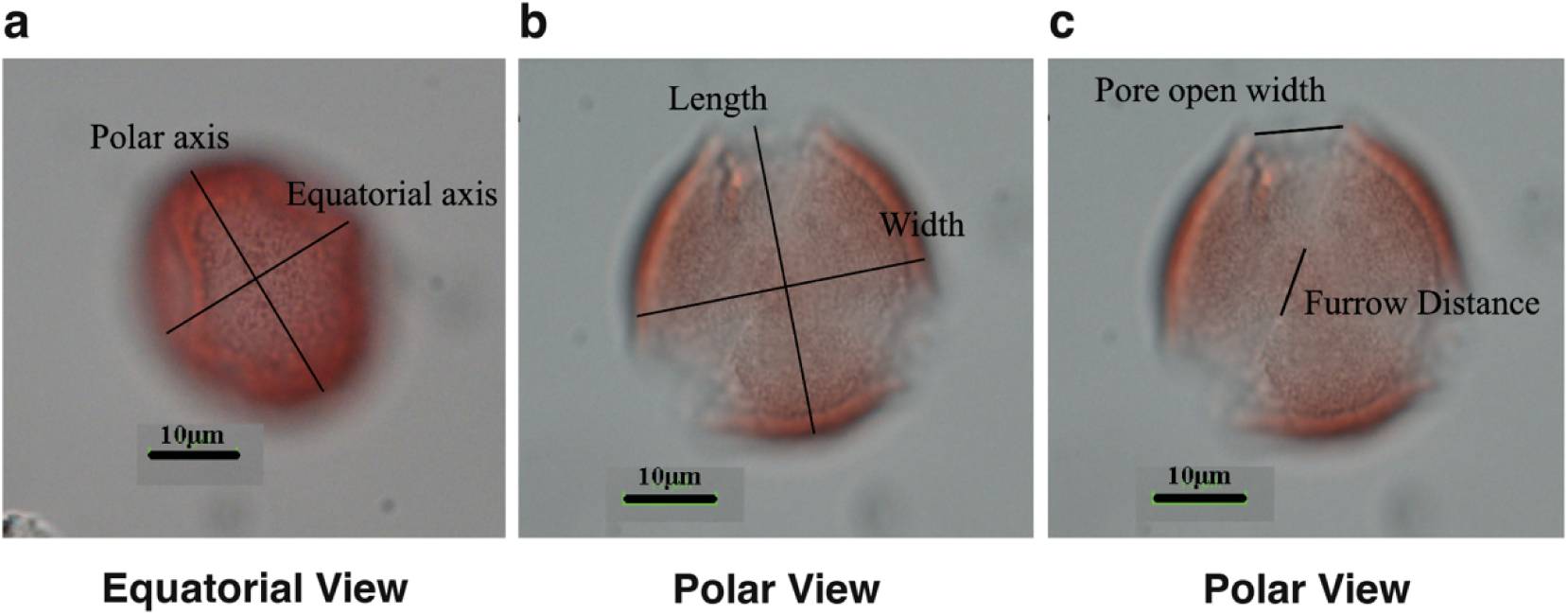
Pollen morphological measurements, **(a)** equatorial view (equatorial axis and polar axis), **(b)** polar view (length and width), and **(c)** polar view (furrow distance and pore open width)

Morphological features of 23 oak species from 3 *Quercus* sections were divided into evergreen/deciduous and five phylogenetic groups. The data, then, was statistically analyzed for differentiation patterns. Each measurement was manually checked by 3 different people before applying the analyses.

The pollen wall consists of three primary layers: the ektexine, endexine and intine. The ektexine and endexine are the outer sporoponeninous, acetolysis-resistant layers of the wall preserved in dispersed fossil pollen. The intine, a non-acetolysis resistant layer, is not preserved after the chemical treatment and not considered here. The ektexine in most angiosperm pollen grains comprises small radial, rod-like elements. The development and distribution of that depend on the extreme morphologic variability of the exine (Faegri and Iversen, 1964). The patterns of ornamentation elements of oak pollen vary species-by-species. Most of them display rod-like elements on the exine under scanning electron microscopes. The terminology of shape and apertures used in this chapter is followed by Erdtman (1952), Faegri and Iversen (1964), Punt et al. (2007), and Hesse et al. (2009). “Perforate” refers to a surface with pores much smaller than 1μm in diameter. Microchannels through the tectum cause those pores (Rowley and Gabarayeva, 2004).

### Phylogenetic signals

ImageJ (Schneider et al., 2012) was used to measure the dimensions of pollen grains observed under light microscopy (LM). The resulting measurements were statistically compared using t-tests implemented in R (version 4.0.1; R Core Team, 2020) through the Rattle graphical user interface (Williams, 2011).

Phylogenetic signal, defined as the statistical non-independence of species trait values resulting from shared evolutionary history (Revell et al., 2008), was evaluated using Moran’s I test implemented in the ape (Paradis and Schliep, 2018) and phytools (Revell, 2011) packages. Additional R packages used in the analyses included picante (Kembel et al., 2010), adephylo (Jombart et al., 2010), ade4 (Dray and Dufour, 2007), phylobase (Hackathon et al., 2020), and geiger (Pennell et al., 2014).

### Morphometric Visualization and Machine Learning Analysis

All morphometric visualizations (Figures 3-7) and machine learning analyses and figures (Figures 12-15) were generated in Python (version 3.14) using Matplotlib (Hunter, 2007), NumPy (Harris et al., 2020), pandas (McKinney, 2010), SciPy (Virtanen et al., 2020), and scikit-learn (Pedregosa et al., 2011), employing a colorblind-safe palette (Okabe and Ito, 2008). To visualize trait variation across the 20-species *Quercus* phylogeny (Hubert et al., 2014), species-level means of the eight light microscopy (LM) traits were standardized to z-scores (sample SD) and plotted as a phylogenetically aligned diverging heatmap centered at zero (Figure 3), complemented by independently scaled small-multiples dot-and-interval profiles (species mean ± 1 SD) with section shading and leaf-habit markers (Figure 4). Section-level polar view dimensions and polar area index (*p*/D) distributions were visualized as raincloud plots combining Gaussian kernel density estimates (scipy.stats.gaussian_kde), boxplots (median and interquartile range, IQR), and jittered individual grain measurements (Figure 5). Species-level equatorial and polar dimensions were summarized using horizontal, section-grouped paired dumbbell plots (mean and IQR), paired with grain-level P/E ratio distributions overlaid on Erdtman’s (1952) pollen shape zones (Figure 6) and *p*/D ratio distributions relative to the grand mean (Figure 7).

**Figure 3.**
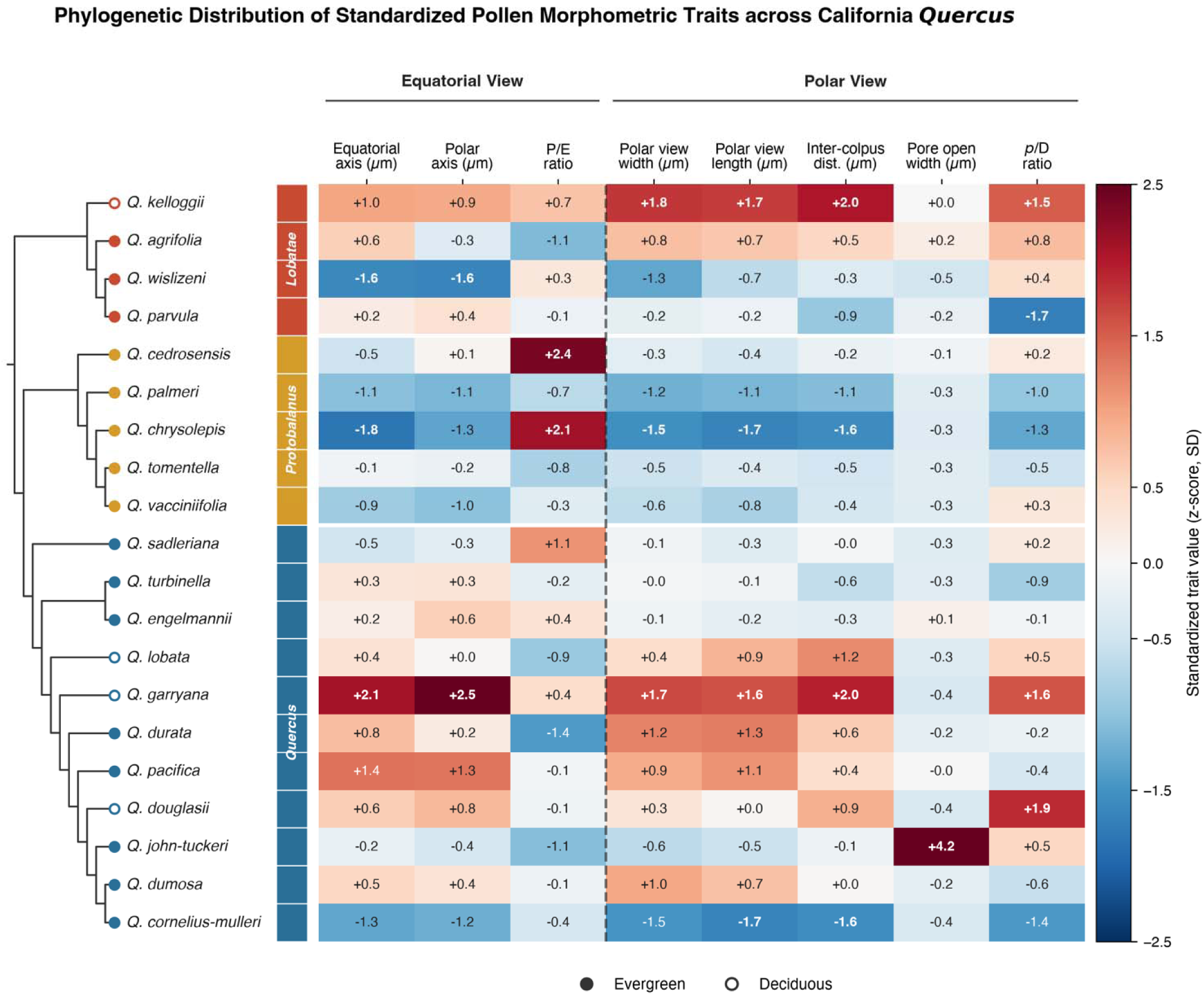
Heatmap of light microscope (LM) measurements: size (lengths of equatorial axis and polar axis), shape (P/E ratio), and furrow distance (*p*/D ratio)

**Figure 4.**
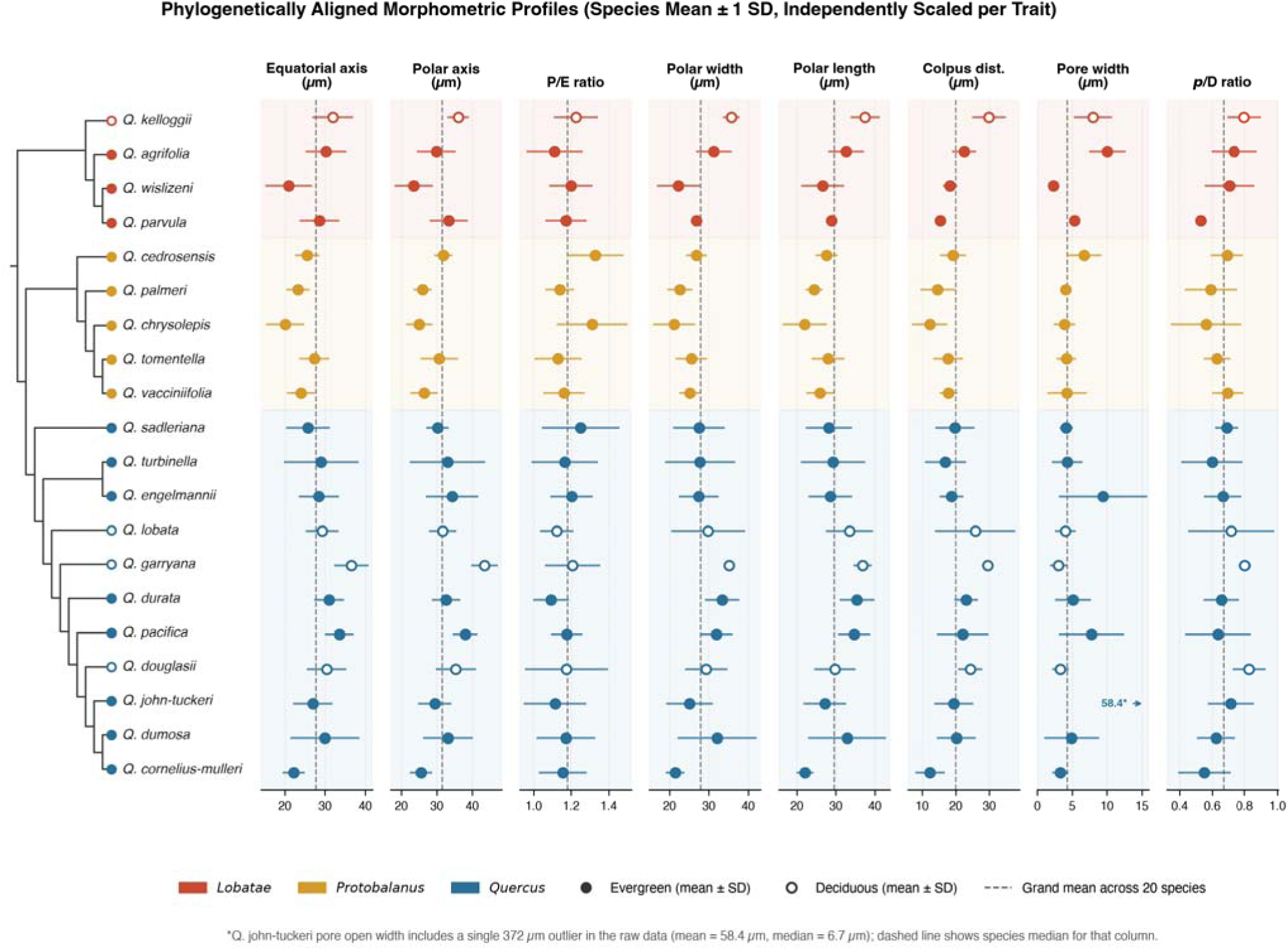
Morphometric profiles; Polar area and Equatorial view measurements in 19 *Quercus* species, *Quercus turbinella, Q. engelmannii, Q. john-tuckeri, Q. cornelius-mulleri, Q. douglassii, Q. dumosa, Q. pacifica, Q. durata, Q. garryana, Q. lobate, Q. saddleriana, Q. tomentella, Q. vaccinifolia, Q. chrysolepis, Q. palmeri, Q. wislizeni, Q. parvula, Q. agrifolia, Q. kelloggii,* within three *Quercus* sections.

**Figure 5.**
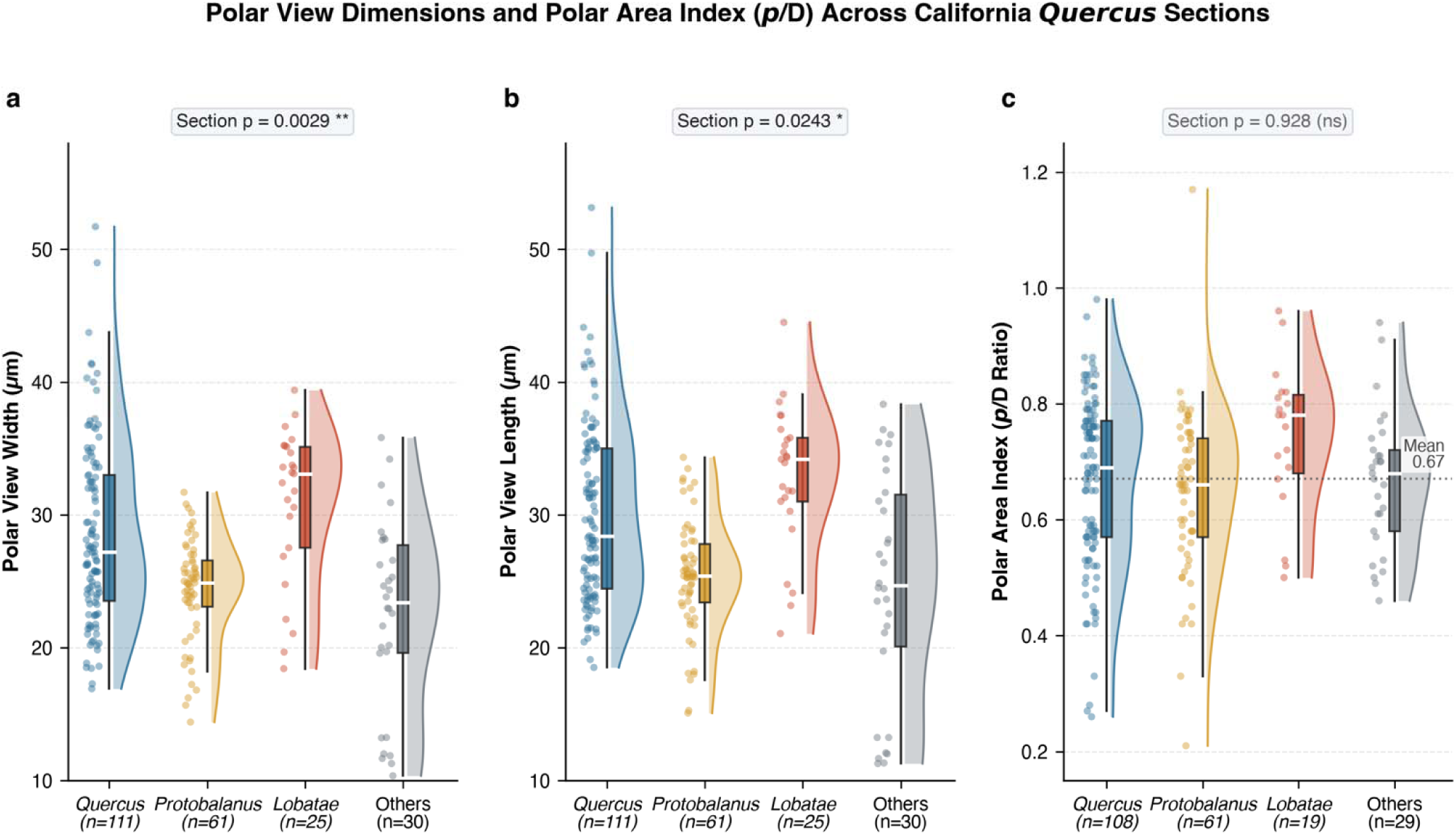
Polar view dimensions and polar area index (*p*/D) in three *Quercus* sections.

**Figure 6.**
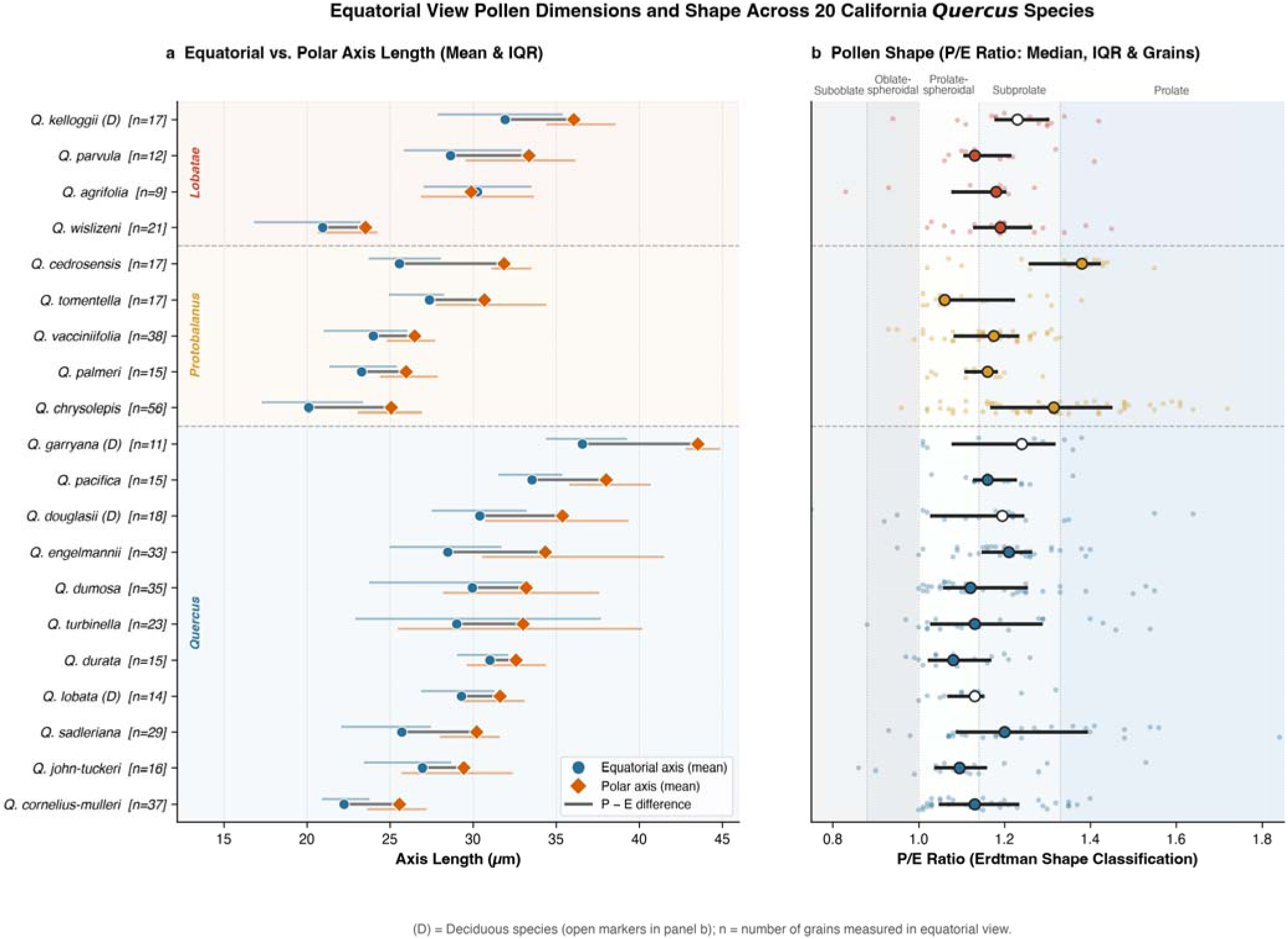
Equatorial view measurements, **(a)** equatorial axis, polar axis, and **(b)** P/E, in 20 *Quercus* species. *Quercus turbinella, Q. engelmannii, Q. john-tuckeri, Q. cedrosensis, Q. cornelius-mulleri, Q. douglassii, Q. dumosa, Q. pacifica, Q. durata, Q. garryana, Q. lobate, Q. saddleriana, Q. tomentella, Q. vaccinifolia, Q. chrysolepis, Q. palmeri, Q. wislizeni, Q. parvula, Q. agrifolia, Q. kelloggii (revise the PE)*

**Figure 7.**
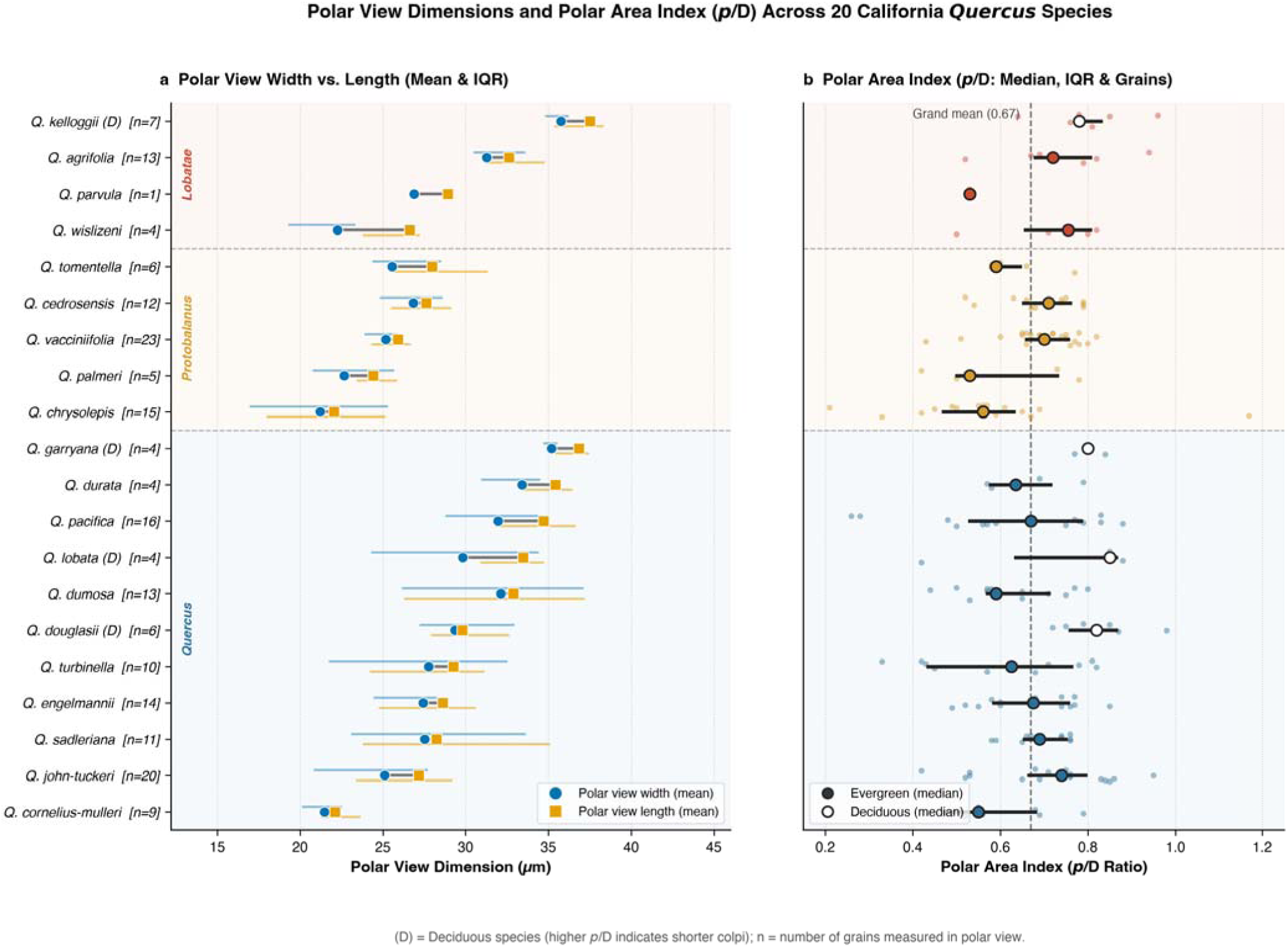
Polar view measurements, **(a)** polar view width, polar view length, and **(b)** p/D, in 20 *Quercus* species. *Quercus turbinella, Q. engelmannii, Q. john-tuckeri, Q. cedrosensis, Q. cornelius-mulleri, Q. douglassii, Q. dumosa, Q. pacifica, Q. durata, Q. garryana, Q. lobate, Q. saddleriana, Q. tomentella, Q. vaccinifolia, Q. chrysolepis, Q. palmeri, Q. wislizeni, Q. parvula, Q. agrifolia, Q. kelloggii*

**Figure 8.**
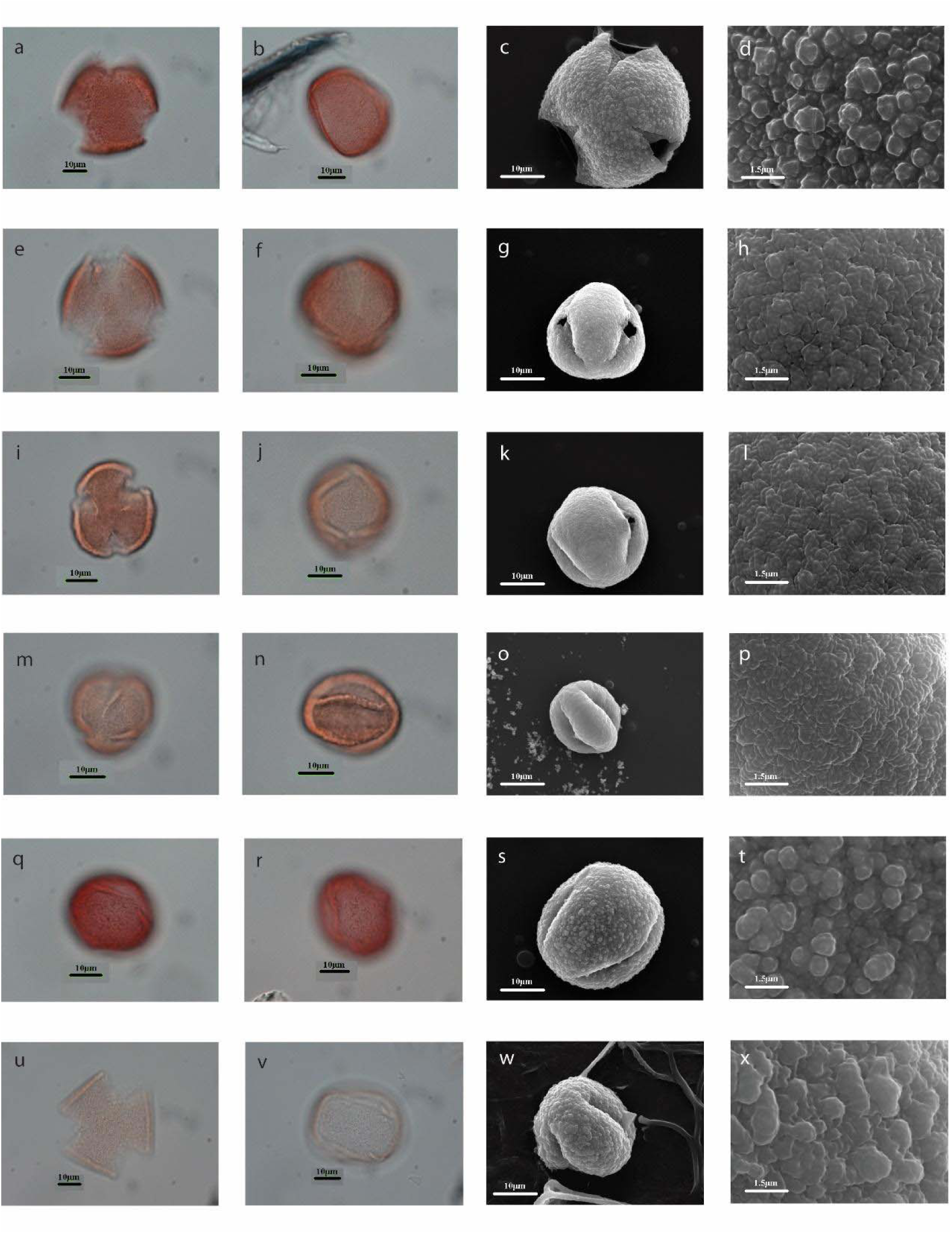
LM and SEM micrographs of pollen grains. (**a)-(d)** Quercus agrifolia (**e)-(h)** Quercus cedrosensis **(i)-(l)** Quercus chrysolepis var vacciniifolia **(m)-(p)** Quercus chrysolepis var vacciniifolia (**q)-(t)** Quercus cornelius-mulleri (**u)-(x)** Quercus douglasii

**Figure 9.**
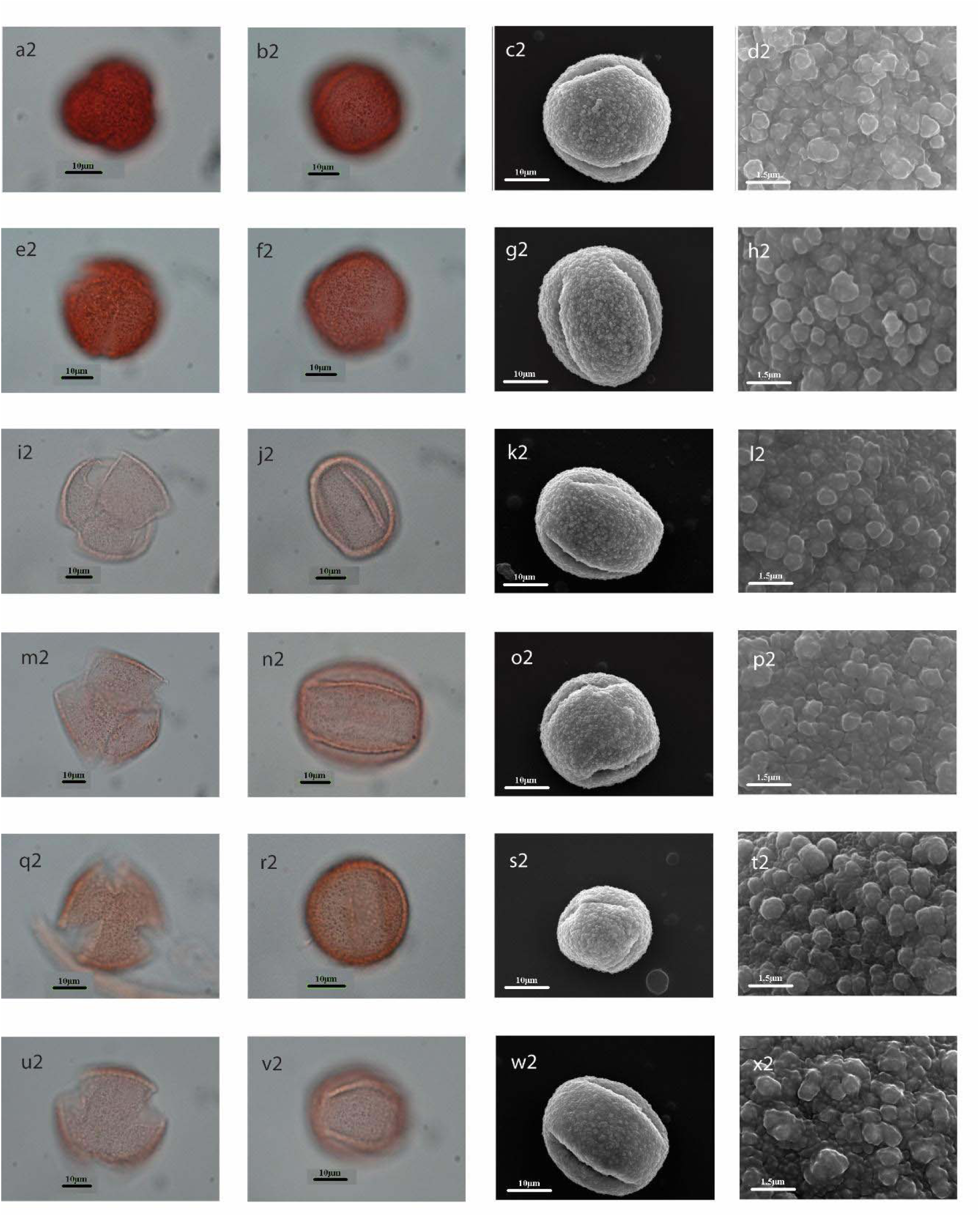
LM and SEM micrographs of pollen grains. **(a2)-(d2)** *Quercus dumosa* **(e2)-(h2)** *Quercus durata* **(i2)-(l2)** *Quercus engelmannii* **(m2)-(p2)** *Quercus garryana* (**q2)-(t2)** *Quercus john-tuckeri* (**u2)-(x2)** *Quercus kelloggii*

**Figure 10.**
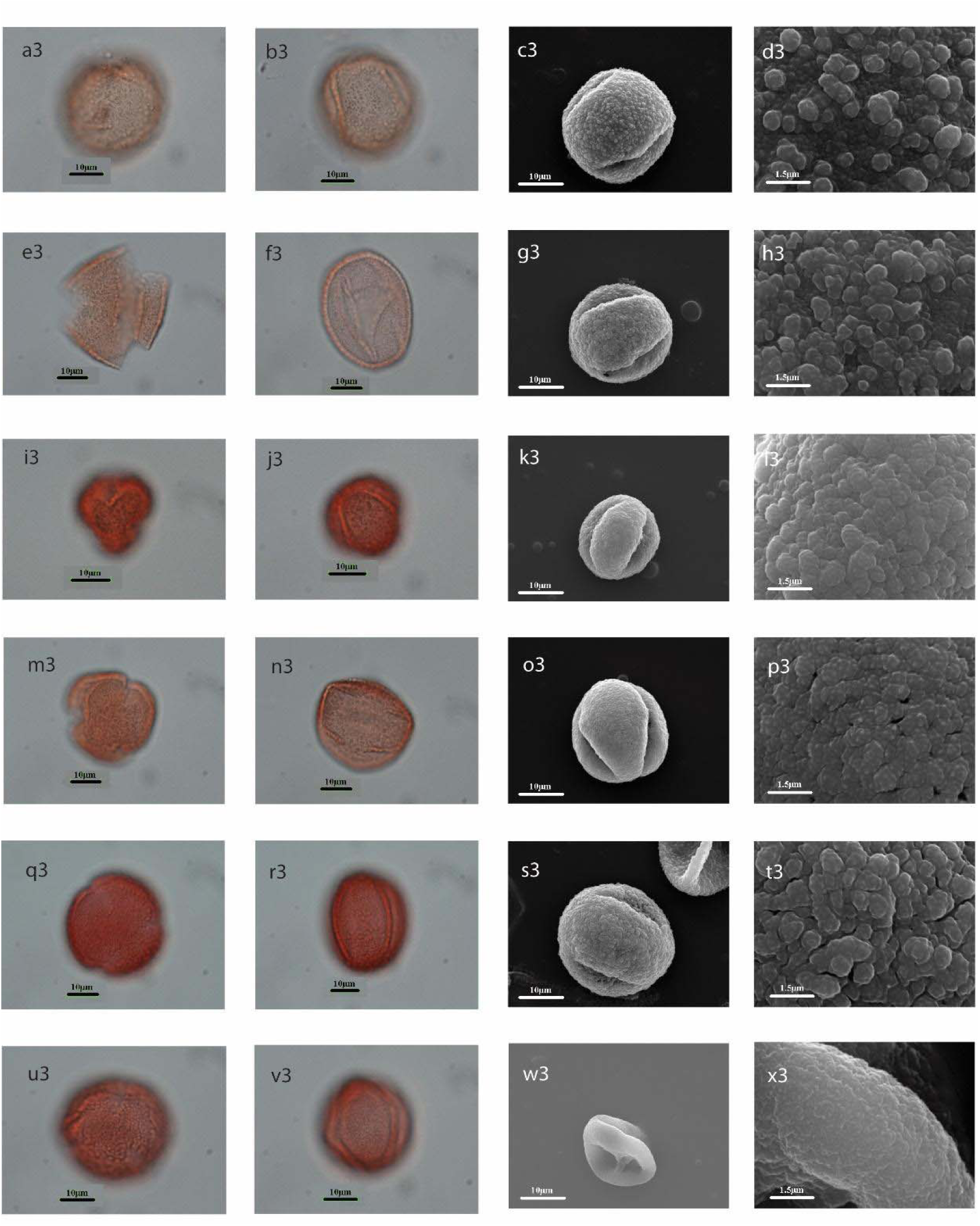
LM and SEM micrographs of pollen grains. **(a3)-(d3)** *Quercus lobata* **(e3)-(h3)** *Quercus pacifica* **(i3)-(l3)** *Quercus palmeri* **(m3)-(n3)** *Quercus parvula* **(o3)-(p3)** *Quercus* **(q3)-(t3)** *Quercus sadleriana* **(u3)-(x3)** *Quercus tomentella*

**Figure 11.**
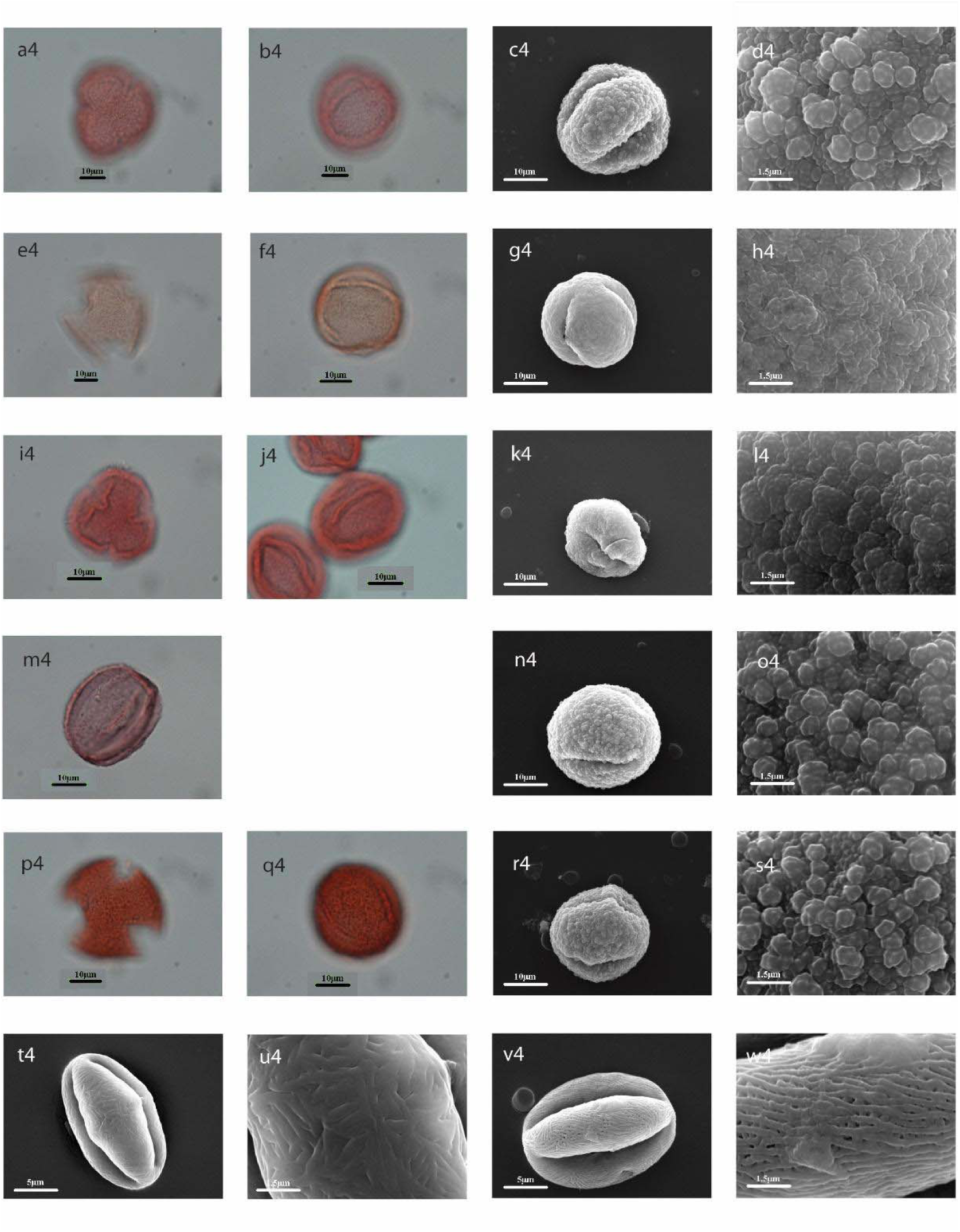
LM and SEM micrographs of pollen grains. **(a4)-(d4)** Quercus turbinella **(e4)-(f4)** Quercus sadleriana (**g4)-(h4)** Quercus vacciniifolia **(i4)-(l4)** Quercus wislizeni **(m4)-(o4)** Quercus X alvordiana (**p4)-(s4)** Quercus X macdonaldii **(t4)-(u4)** Chrysolepis chrysophylla **(t4)-(u4)** Notholithocarpus densiflorus var. echinoides

**Figure 12.**
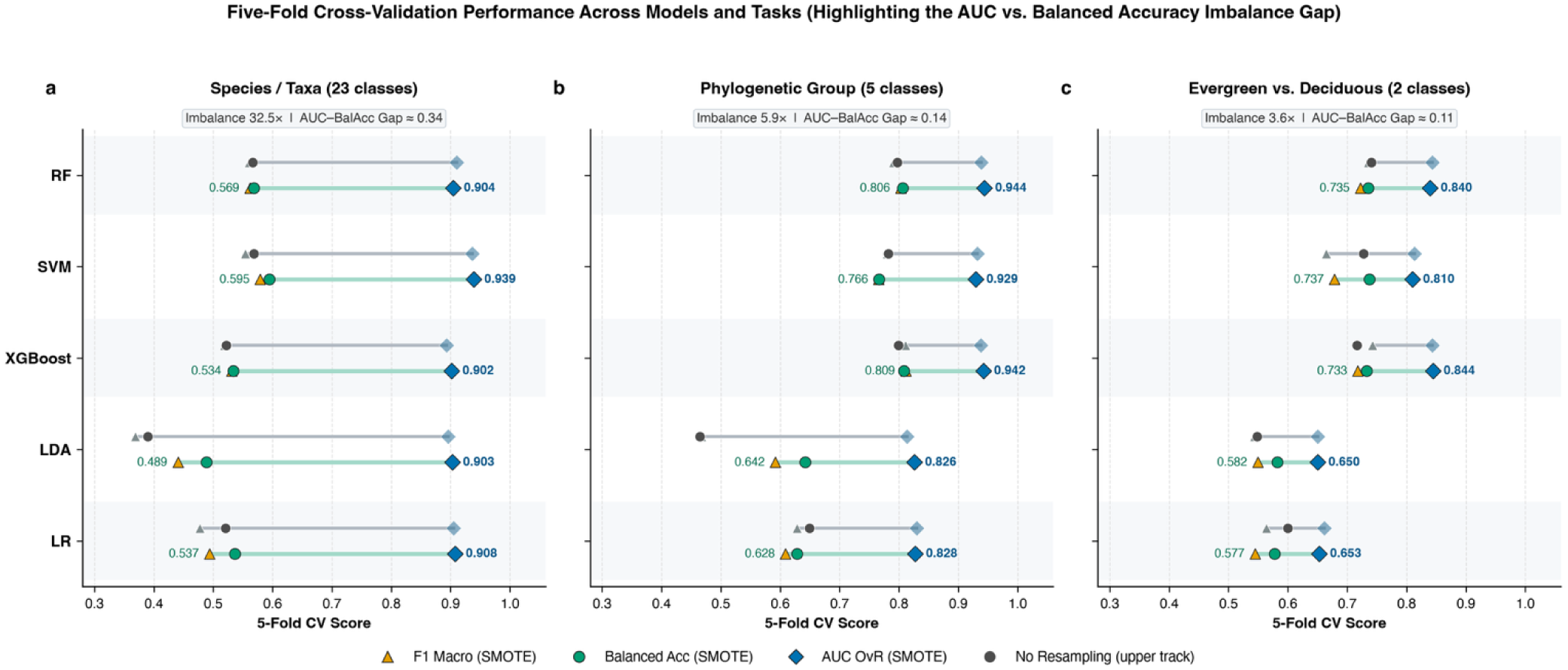
Five-fold cross-validation accuracy, F1 (weighted and macro), and AUC results of 23 species, 5 phylogenetic groups, and evergreen/deciduous groups (left to right) in models, RF, SVM, XGBoost, LDA, and LR (Y axis).

Five supervised machine learning algorithms, random forest (RF), support vector machine (SVM), gradient boosting (referred to as XGBoost), linear discriminant analysis (LDA), and logistic regression (LR), were implemented in Python (version 3.14) using scikit-learn (Pedregosa et al., 2011) to classify California *Quercus* pollen across three tasks: 23 species/taxa, five phylogenetic groups (G1-G5), and evergreen versus deciduous leaf habit, using ten features (eight numeric LM measurements and two label-encoded SEM surface ornamentation variables). RF was configured with 200 decision trees (n_estimators = 200), bootstrap aggregation, and balanced class weights (class_weight = “balanced”). SVM employed a radial basis function (RBF) kernel (C = 10, γ = “scale”, class_weight = “balanced”) with probability estimation enabled for ROC-AUC computation. The gradient boosting model was implemented via GradientBoostingClassifier with 200 boosting stages, a learning rate of 0.1, and a maximum tree depth of four. LDA used the least-squares (lsqr) solver with automatic shrinkage regularization to mitigate multicollinearity, and LR was fitted with the LBFGS optimizer (C = 1.0, max_iter = 2000, class_weight = “balanced”). All stochastic models, data splits, and resampling procedures were initialized with a fixed random seed (random_state = 42) to ensure reproducibility.

Model evaluation was performed using five-fold stratified cross-validation (StratifiedKFold, n_splits = 5, shuffle = True). Within each fold, missing feature values were imputed using the training-fold median and predictor variables were standardized to zero mean and unit variance (StandardScaler); these preprocessing parameters were then applied to the held-out test fold to prevent data leakage. To evaluate the impact of class imbalance, three in-fold resampling strategies, the Synthetic Minority Over-sampling Technique (SMOTE, k = 5 nearest neighbors, falling back to random duplication when class size < k + 1; Chawla et al., 2002), random oversampling (ROS), and random undersampling (RUS), were applied exclusively to the scaled training fold and compared against an unresampled baseline. Out-of-fold predictions and predicted probabilities were aggregated across all five folds to compute overall accuracy, balanced accuracy, weighted F1-score, macro F1-score, and area under the ROC curve (AUC; binary for evergreen versus deciduous, and macro-averaged one-versus-rest [OvR] after label binarization for multiclass tasks). Model performance and resampling effects were visualized using multi-metric Cleveland dot-gap plots (Figure 12), ROC curves with zoomed high-sensitivity insets (Figure 13), row-normalized confusion matrices (Figure 14), and baseline-anchored resampling delta dumbbell plots (Figure 15).

**Figure 13.**
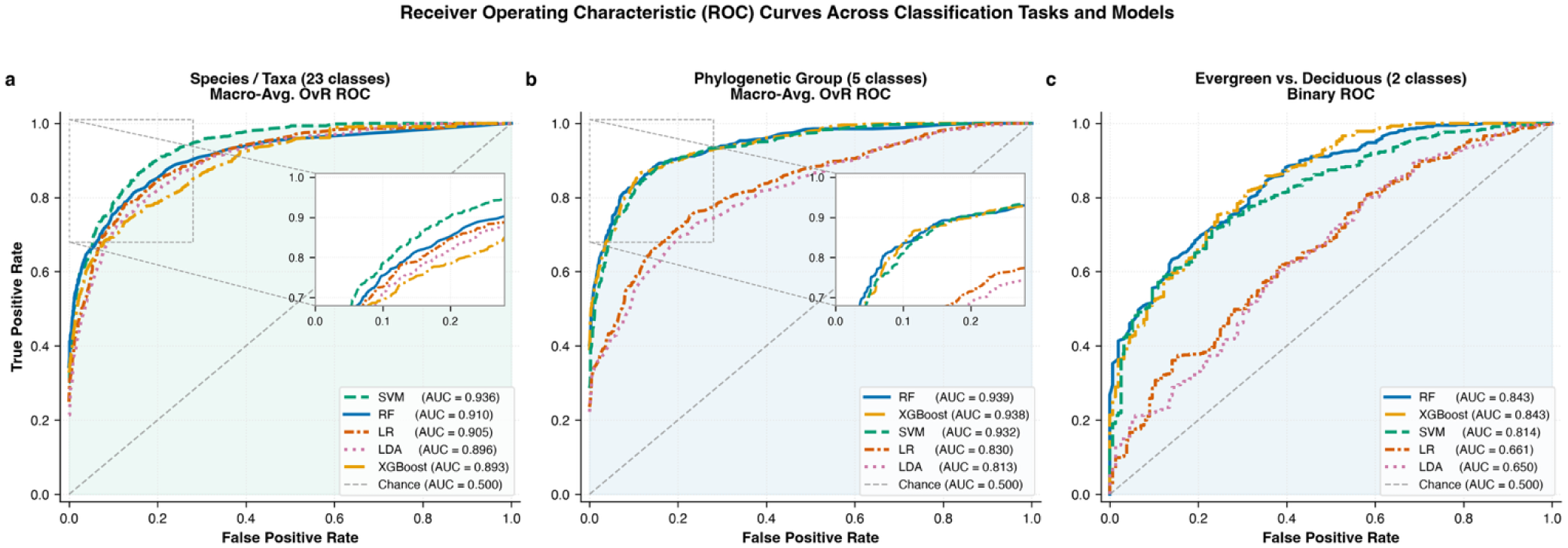
Receiver Operating Characteristic (ROC) curves of **(a)** 23 species, **(b)** 5 phylogenetic groups, and **(c)** evergreen/deciduous groups in models, LR, LDA, XGBoost, SVM, and RF

**Figure 14.**
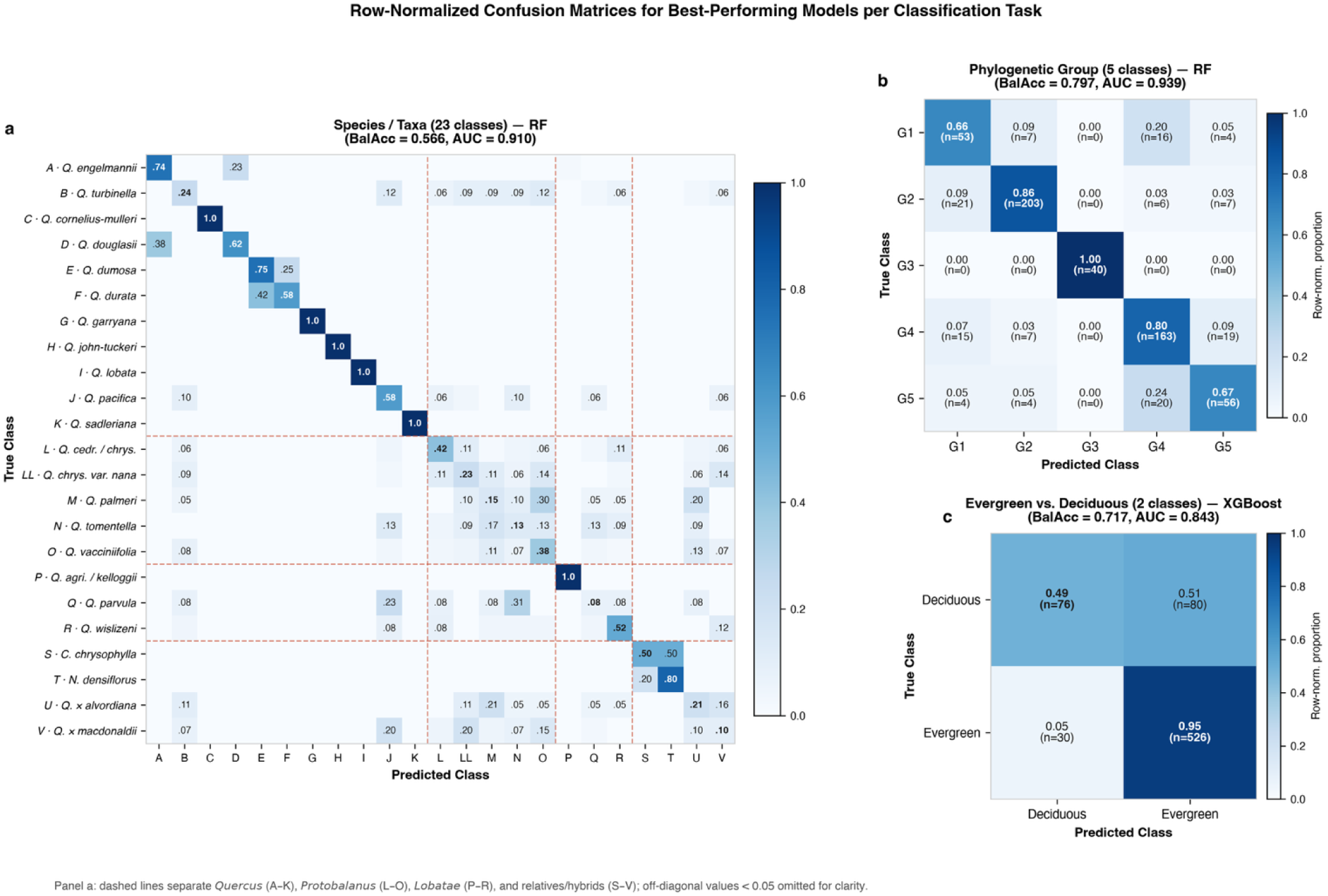
Normalized confusion matrices of the best performances in **(a)** 23 species (RF), **(b)** 5 phylogenetic groups (RF), and **(c)** evergreen/deciduous groups (XGBoost)

## Results

### Light microscope (LM) and scanning electron microscope (SEM) measurements

Pollen grain size was quantified under light microscopy (LM) by measuring equatorial and polar axes in equatorial view (n = 485) and grain width and length in polar view (n = 227; n = 712 grains total across all examined taxa). Across all specimens, the mean equatorial axis length was 26.52 ± 6.40 μm (range: 11.28-53.14 μm; 25.65 ± 5.97 μm, range: 11.68-50.66 μm in equatorial view) and the mean polar axis length was 30.13 ± 6.48 μm (range: 18.08-60.70 μm). In polar view, pollen grain length averaged 28.38 ± 6.89 μm (range: 11.28-53.14 μm; 28.94 ± 6.43 μm, range: 15.08-53.14 μm across the 20 *Quercus* species) and width averaged 26.84 ± 6.65 μm (range: 10.36-51.70 μm; 27.50 ± 6.33 μm, range: 14.40-51.70 μm across the 20 *Quercus* species) (Table 3; Figures 3-7). Pollen shape was classified according to the system proposed by Erdtman (1952). Based on LM measurements, pollen grains spanned from suboblate (P/E = 0.75-0.88) through oblate-spheroidal (0.88-1.00), prolate-spheroidal (1.00-1.14), and subprolate (1.14-1.33) to prolate (1.33-2.00), with an overall P/E ratio of 1.19 ± 0.15 (range: 0.75-1.84; Figure 6b). Significant differences in P/E ratios were observed among the three *Quercus* sections (p = 0.0155) and between evergreen and deciduous oaks (p = 0.0317), whereas overall species-level variation in P/E was not statistically significant (*p* = 0.9989; Table 4). The polar area index (*p*/D), defined as the ratio of the distance between two colpi to the pollen grain length in polar view, ranged from 0.21 to 1.17, with a mean value of 0.67 ± 0.14 across valid measurements (n = 217; Table 3; Figures 3-5 and 7). Student’s t-tests were performed on 20 *Quercus* species after excluding hybrid taxa, *Chrysolepis chrysophylla*, and *Notholithocarpus densiflorus*, demonstrating significant differences in pollen size and shape among species, among sections, and between evergreen and deciduous oaks (Table 4). Phylogenetic signal was evaluated using Moran’s I test for the same 20 *Quercus* species; among the measured morphological variables, only pollen length in polar view exhibited a significant phylogenetic signal (*p* < 0.05), with *p*-values of 0.041 and 0.042 obtained from the two Moran’s I analyses (Tables 5).

**Table 3.**
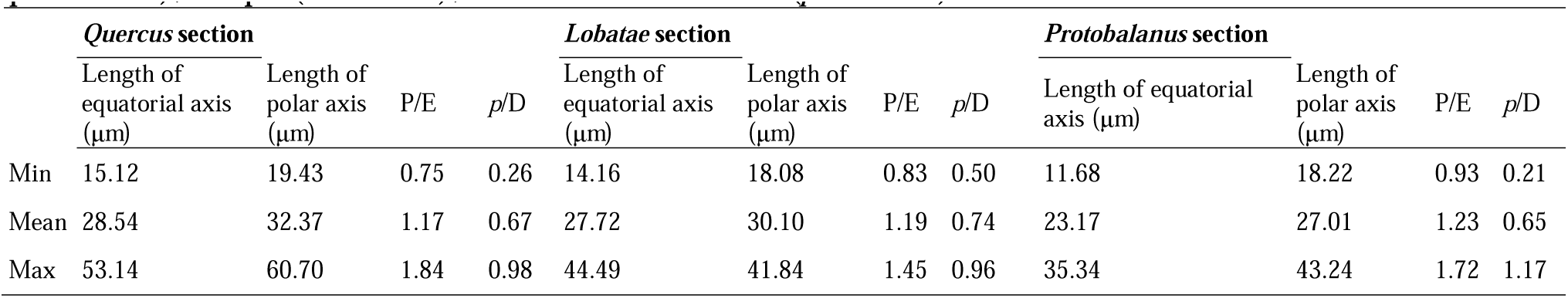
Light microscope measurements in three *Quercus* sections. size (lengths of equatorial axis and polar axis), shape (P/E ratio), and furrow distance (*p*/D ratio)

**Table 4.**
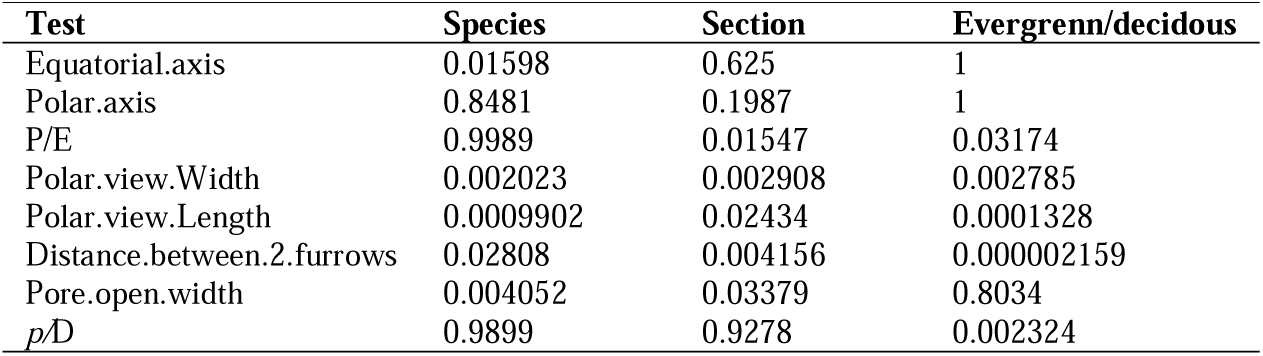
P-value of T-test on 20 species, 3 sections, and evergreen-decidous oaks.

| **Test** | **Species** | **Section** | **Evergrenn/decidous** |
|---|---|---|---|
| Equatorial.axis | 0.01598 | 0.625 | 1 |
| Polar.axis | 0.8481 | 0.1987 | 1 |
| P/E | 0.9989 | 0.01547 | 0.03174 |
| Polar.view.Width | 0.002023 | 0.002908 | 0.002785 |
| Polar.view.Length | 0.0009902 | 0.02434 | 0.0001328 |
| Distance.between.2.furrows | 0.02808 | 0.004156 | 0.000002159 |
| Pore.open.width | 0.004052 | 0.03379 | 0.8034 |
| *p/*D | 0.9899 | 0.9278 | 0.002324 |

Most California *Quercus* pollen grains exhibited scabrate or verrucate exine ornamentation. SEM observations revealed four principal exine exine ornamentation patterns: psilate-verrucate, verrucate, verrucate-scabrate, and psilate-scabrate (Table 6). These exine ornamentation patterns also differed in the density (sparse or dense) and distribution (regular or irregular) of perforations. Irregularly distributed scabrate ornamentation was the predominant exine pattern observed among the modern California *Quercus* species examined.

**Table 5.**
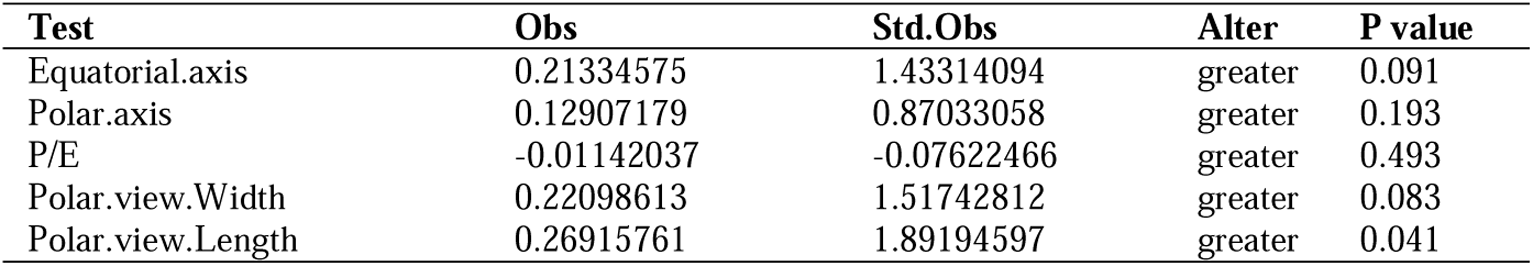
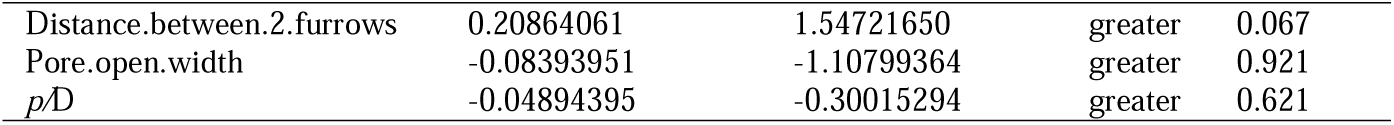
Moran’s test on 20 species. Adjustment method for multiple comparisons: none. Permutation number: 999.

| **Test** | **Obs** | **Std.Obs** | **Alter** | **P value** |
|---|---|---|---|---|
| Equatorial.axis | 0.21334575 | 1.43314094 | greater | 0.091 |
| Polar.axis | 0.12907179 | 0.87033058 | greater | 0.193 |
| P/E | -0.01142037 | -0.07622466 | greater | 0.493 |
| Polar.view.Width | 0.22098613 | 1.51742812 | greater | 0.083 |
| Polar.view.Length | 0.26915761 | 1.89194597 | greater | 0.041 |
| Distance.between.2.furrows | 0.20864061 | 1.54721650 | greater | 0.067 |
| Pore.open.width | -0.08393951 | -1.10799364 | greater | 0.921 |
| *p*/D | -0.04894395 | -0.30015294 | greater | 0.621 |

**Table 6.**
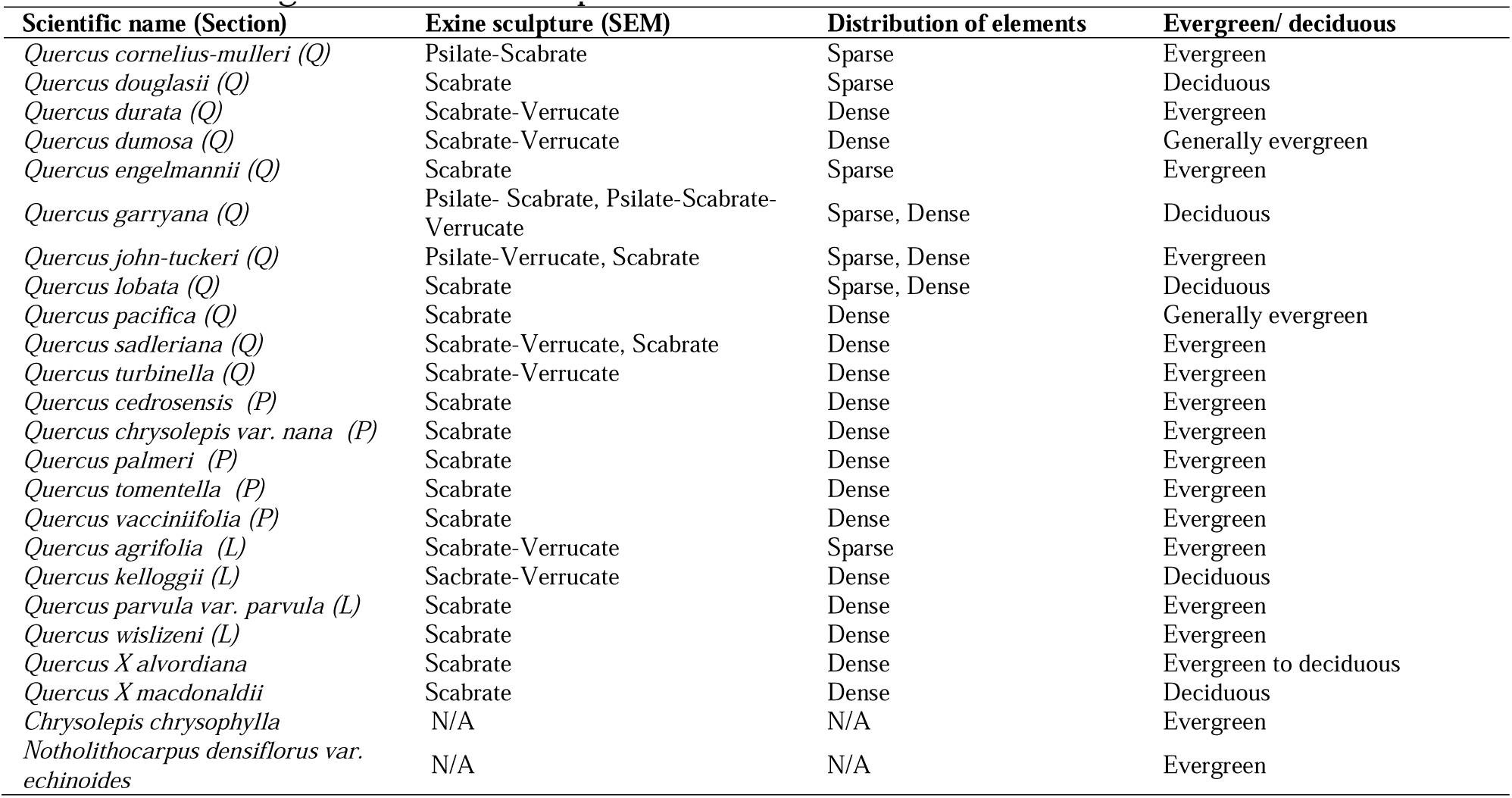
Scanning electron microscope measurements. size and distribution of ornamentation elements.

| **Scientific name (Section)** | **Exine sculpture (SEM)** | **Distribution of elements** | **Evergreen/ deciduous** |
|---|---|---|---|
| *Quercus cornelius-mulleri (Q)* | Psilate-Scabrate | Sparse | Evergreen |
| *Quercus douglasii (Q)* | Scabrate | Sparse | Deciduous |
| *Quercus durata (Q)* | Scabrate-Verrucate | Dense | Evergreen |
| *Quercus dumosa (Q)* | Scabrate-Verrucate | Dense | Generally evergreen |
| *Quercus engelmannii (Q)* | Scabrate | Sparse | Evergreen |
| *Quercus garryana (Q)* | Psilate- Scabrate, Psilate-Scabrate-Verrucate | Sparse, Dense | Deciduous |
| *Quercus john-tuckeri (Q)* | Psilate-Verrucate, Scabrate | Sparse, Dense | Evergreen |
| *Quercus lobata (Q)* | Scabrate | Sparse, Dense | Deciduous |
| *Quercus pacifica (Q)* | Scabrate | Dense | Generally evergreen |
| *Quercus sadleriana (Q)* | Scabrate-Verrucate, Scabrate | Dense | Evergreen |
| *Quercus turbinella (Q)* | Scabrate-Verrucate | Dense | Evergreen |
| *Quercus cedrosensis (P)* | Scabrate | Dense | Evergreen |
| *Quercus chrysolepis var. nana (P)* | Scabrate | Dense | Evergreen |
| *Quercus palmeri (P)* | Scabrate | Dense | Evergreen |
| *Quercus tomentella (P)* | Scabrate | Dense | Evergreen |
| *Quercus vacciniifolia (P)* | Scabrate | Dense | Evergreen |
| *Quercus agrifolia (L)* | Scabrate-Verrucate | Sparse | Evergreen |
| *Quercus kelloggii (L)* | Sacbrate-Verrucate | Dense | Deciduous |
| *Quercus parvula var. parvula (L)* | Scabrate | Dense | Evergreen |
| *Quercus wislizeni (L)* | Scabrate | Dense | Evergreen |
| *Quercus X alvordiana* | Scabrate | Dense | Evergreen to deciduous |
| *Quercus X macdonaldii* | Scabrate | Dense | Deciduous |
| *Chrysolepis chrysophylla* | N/A | N/A | Evergreen |
| *Notholithocarpus densiflorus var. echinoides* | N/A | N/A | Evergreen |

#### 1. Evergreen and deciduous oaks

This study included 18 evergreen and 5 deciduous *Quercus* and other Fagaceae species native to California. One hybrid species, *Quercus* × *alvordiana*, exhibits both evergreen and deciduous leaf habits and was therefore excluded from the evergreen-deciduous comparison. Based on Student’s t-tests performed in R (Rattle package; Table 4), comparisons of equatorial and polar axis lengths between evergreen and deciduous oak pollen showed no significant differences (*p* = 1.00 for both). However, significant differences were detected in P/E ratio (*p* = 0.0317), polar view width (*p* = 0.0028), polar view length (*p* = 0.00013), inter-colpus distance (*p* < 0.0001), and polar area index (*p*/D; *p* = 0.0023; Table 4). Across the 20 *Quercus* species, deciduous taxa exhibited a markedly higher mean *p*/D ratio (0.80 ± 0.12, n = 20) than evergreen taxa (0.65 ± 0.14, n = 168; Figure 7b), indicating that deciduous oak pollen has relatively shorter colpi than evergreen oak pollen. Under scanning electron microscopy (SEM), three species, *Quercus cornelius-mulleri*, *Quercus garryana*, and *Quercus john-tuckeri*, exhibited psilate exine ornamentation components (psilate-scabrate or psilate-verrucate; Table 6), two of which are evergreen and one (*Q. garryana*) deciduous. Moran’s I analysis was not performed for the evergreen and deciduous groups because these ecological categories do not represent monophyletic lineages.

#### 2. Quercus sections: Quercus, Protobalanus, and Lobatae

The *Quercus* section was the only section represented by species distributed in both the Old World and the New World in this study (Manos and Stanford, 2001). Eleven non-hybrid species belonging to the *Quercus* section were examined using both light microscopy (LM) and scanning electron microscopy (SEM) (Table 2). Among the three sections, the *Quercus* section exhibited the greatest overall variation in pollen size, shape, and exine ornamentation, as well as the largest average equatorial-view pollen size, with mean equatorial and polar axis lengths of 28.54 ± 6.43 μm (n = 357) and 32.37 ± 6.87 μm (n = 246), respectively, and a mean P/E ratio of 1.17 ± 0.15 (Tables 3 and 4; Figures 3-6). In polar view, mean width and length were 28.46 ± 6.84 μm and 30.01 ± 6.76 μm (n = 111), with a mean *p*/D of 0.67 ± 0.15 (n = 108; Figures 5 and 7). Most pollen grains were prolate-spheroidal to subprolate in shape, and exine ornamentation included psilate-scabrate, scabrate, psilate-verrucate, and scabrate-verrucate patterns with both sparse and dense distributions of ornamentation elements (Table 6).

Five species belonging to the *Protobalanus* section were included in this study (Table 2). Restricted to the New World, the *Protobalanus* section exhibited the smallest average pollen size and least size variation among the three sections, with mean equatorial and polar axis lengths of 23.17 ± 4.40 μm (n = 204) and 27.01 ± 4.23 μm (n = 143), and the smallest polar view width (24.36 ± 3.90 μm) and length (25.37 ± 4.23 μm; n = 61; Figures 3-7). In contrast, *Protobalanus* exhibited the highest mean P/E ratio among the three sections (1.23 ± 0.17; range: 0.93-1.72), with *Quercus cedrosensis* and *Quercus chrysolepis* extending into the prolate zone (P/E > 1.33; Figure 6b). Exine ornamentation was relatively uniform, consisting predominantly of dense scabrate ornamentation (Table 6).

Four species belonging to the *Lobatae* section were included in this study (Table 2). Like *Protobalanus*, this section is restricted to the New World. Mean equatorial and polar axis lengths were 27.72 ± 6.72 μm (n = 84) and 30.10 ± 6.93 μm (n = 59; mean P/E = 1.19 ± 0.12), which were intermediate between those of the *Quercus* and *Protobalanus* sections but more closely resembled the *Quercus* section (Figures 3, 4, and 6). In polar view, *Lobatae* exhibited the largest mean width (30.91 ± 5.77 μm) and length (32.88 ± 5.40 μm; n = 25), as well as the highest mean *p*/D ratio (0.74 ± 0.13; n = 19; Figure 5). Exine ornamentation included scabrate and scabrate-verrucate patterns with both sparse and dense element distributions (Table 6). Within *Lobatae*, Moran’s I analysis detected a significant phylogenetic signal for the distance between two colpi (*p* = 0.035; Table 7).

**Table 7.**
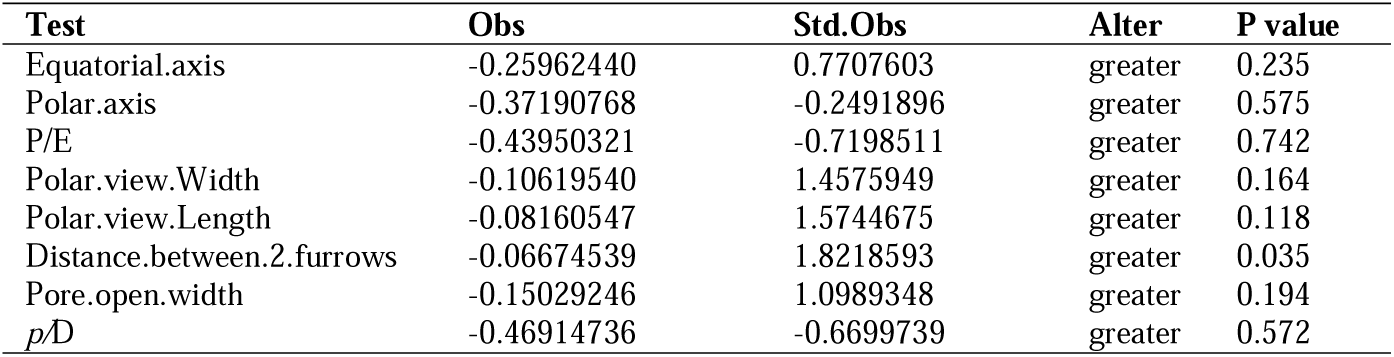
Moran’s test on Section *Lobatae*. Adjustment method for multiple comparisons: none Permutation number: 999.

The remaining taxa (*Quercus* × *alvordiana*, *Q.* × *macdonaldii*, *Chrysolepis chrysophylla*, and *Notholithocarpus densiflorus* var. *echinoides*, grouped as “Others”) had mean equatorial and polar axis lengths of 24.49 ± 6.25 μm (n = 67) and 27.30 ± 3.77 μm (n = 37; mean P/E = 1.13 ± 0.10), placing their equatorial-view pollen sizes intermediate between *Protobalanus* and the *Quercus*/*Lobatae* sections. In addition, variation in pollen size within the *Lobatae* section (equatorial SD = 6.72 μm) was substantially greater than in *Protobalanus* (SD = 4.40 μm), despite both sections containing a similar number of species. Although polar view width (*p* = 0.0029), polar view length (*p* = 0.0243), and P/E ratio (*p* = 0.0155) differed significantly among the three *Quercus* sections, no significant sectional difference was detected in the *p*/D ratio (*p* = 0.928; Table 4; Figure 5).

### Machine learning classification and prediction

The morphometric dataset was classified into three prediction tasks: 23 species/taxa, five phylogenetic groups (G1-G5), and evergreen versus deciduous taxa. Five supervised machine learning models, logistic regression (LR), linear discriminant analysis (LDA), gradient boosting (XGBoost), support vector machine (SVM), and random forest (RF), were evaluated using five-fold stratified cross-validation. Without resampling, the 23-species classification achieved macro-averaged one-versus-rest (OvR) AUC values ranging from 0.893 to 0.936 (0.902-0.939 with SMOTE), the five phylogenetic groups achieved AUC values ranging from 0.813 to 0.939 (0.826-0.944 with SMOTE), and the evergreen versus deciduous classification achieved binary AUC values ranging from 0.650 to 0.843 (0.650-0.844 with SMOTE; Figure 12). Receiver operating characteristic (ROC) curves demonstrated strong discriminatory performance across tasks, particularly for RF, SVM, and XGBoost (Figure 13). Baseline overall classification accuracies ranged from 0.461 to 0.583 for the 23-species task (balanced accuracy: 0.390-0.568), 0.597 to 0.829 for the five phylogenetic groups (balanced accuracy: 0.464-0.799), and 0.631 to 0.846 for evergreen versus deciduous taxa (balanced accuracy: 0.548-0.741). Class-level prediction patterns and misclassifications were further illustrated by the row-normalized confusion matrices for the top-performing baseline models (RF for 23 species and five phylogenetic groups; XGBoost for evergreen versus deciduous; Figure 14). To address class imbalance, the synthetic minority oversampling technique (SMOTE), random oversampling (ROS), and random undersampling (RUS) were evaluated inside each cross-validation fold for all five algorithms across all three classification tasks (Figure 15).

Comparisons of the best balanced accuracy (bBA), best AUC (bAUC), and imbalance ratio (IR = n(majority class)/n(minority class)) confirmed that the 23-species classification exhibited the most severe class imbalance (IR = 32.5×). For this task, the highest balanced accuracy was achieved by the SMOTE-SVM model (0.595), representing an improvement of 2.7 percentage points over the unresampled SVM baseline (0.568; Table 8; Figure 15a). In contrast, RUS degraded classification performance across all 23-species models and most five-phylogenetic-group models. Under RUS, balanced accuracy for the 23-species task dropped to 0.344-0.447, while AUC declined to 0.774-0.856. The highest balanced accuracy obtained under RUS was 0.739 (RF) for the five phylogenetic groups and 0.767 (XGBoost) for the evergreen versus deciduous task, where RUS outperformed both SMOTE and ROS despite a slight reduction in AUC (0.838 vs. 0.844 under SMOTE-XGBoost; Figure 15c). Across tasks, the imbalance ratio decreased from 32.5× (23 species) to 5.9× (five phylogenetic groups) and 3.6× (evergreen versus deciduous). Correspondingly, the gap between best balanced accuracy and best AUC narrowed from 0.34 (23 species) to 0.14 (five phylogenetic groups) and 0.08 (evergreen versus deciduous; Table 8; Figure 12).

**Table 8.** Comparisons of Balance Accuracy, Best AUC, and Imbalance values.

| **Task** | **Classes** | **Imbalance** | **Best BalAcc** | **Best AUC** | **Gap** |
|---|---|---|---|---|---|
| Species | 23 | 32.5× | 0.595 (SMOTE, SVM) | 0.939 (SMOTE/ROS, SVM) | ~0.34 |
| Phylogenetic Group | 5 | 5.9× | 0.809 (SMOTE, XGBoost) | 0.944 (SMOTE, RF) | ~0.14 |
| Evergreen/Deciduous | 2 | 3.6× | 0.767 (RUS, XGBoost) | 0.844 (SMOTE, XGBoost) | ~0.08 |

## Discussion

### Light microscope (LM) and scanning electron microscope (SEM) measurements

High variation in pollen size, shape, and *p*/D ratios was observed among California *Quercus* species (Figures 3-7). Differences in pollen dimensions and shape between evergreen and deciduous oak species were also detected (Table 4). Deciduous oak pollen exhibited higher *p*/D ratios (mean 0.80 ± 0.12 vs. 0.65 ± 0.14 in evergreen taxa; *p* = 0.0023), indicating shorter colpi than evergreen oak pollen. In particular, *Quercus douglasii*, *Q. garryana*, and *Q. kelloggii* displayed the highest mean *p*/D ratios among the studied species (with *Q. lobata* also exhibiting an elevated median *p*/D; Figures 3 and 7b). Together, these represent the four non-hybrid deciduous oaks included in our samples (excluding *Quercus* × *macdonaldii*). However, the functional relationship between shorter colpi and deciduous leaf habit or adaptation to dry environments remains unclear.

Variation in pollen size, shape, and surface ornamentation was highest in the *Quercus* section, which also exhibited the largest average equatorial-view pollen size (mean equatorial axis 28.54 ± 6.43 μm, polar axis 32.37 ± 6.87 μm; Table 3; Figure 6). This pattern may partly reflect the larger number of species sampled in this section (n = 11). In contrast, the New World section *Protobalanus* exhibited the smallest average pollen size (mean equatorial axis 23.17 ± 4.40 μm, polar axis 27.01 ± 4.23 μm) and lowest morphological variation among the three studied sections (Figures 3-7). This group is characterized by a relatively smooth exine surface with dense scabrate/rod-like ornamentation (Denk and Grimm, 2009). The greater similarity in pollen size between the *Quercus* and *Lobatae* sections corresponds with their closer phylogenetic relationship relative to *Protobalanus* (Figures 1, 3, and 4; Manos and Stanford, 2001; Denk and Grimm, 2009). Student’s t-tests on the 20 non-hybrid *Quercus* species (excluding *Quercus* hybrids, *Chrysolepis*, and *Notholithocarpus*) revealed significant differences in pollen size and shape among species, among sections, and between evergreen and deciduous oaks (Table 4). Moran’s I tests on the same 20 species indicated that only polar-view length exhibited a significant phylogenetic signal across all taxa (*p* = 0.041; Table 5), suggesting that polar-view length retains evolutionary signal in California oaks. Within the *Lobatae* section (*Q. agrifolia*, *Q. kelloggii*, *Q. parvula*, and *Q. wislizeni*), a significant phylogenetic signal was also detected for the distance between two colpi (*p* = 0.035; Table 7). Further investigations should focus on quantitative surface ultrastructure and trait-environment relationships.

Scanning electron microscopy (SEM) images provide detailed information on exine ornamentation patterns of *Quercus* pollen. Previous SEM studies of North American oak pollen have primarily focused on Fagaceae phylogenetic relationships and structural descriptions, including Solomon’s (1983a, 1983b) studies of white and red oaks in eastern North America and Médus and Flores’ (1984) study of Mexican oak species. Based on the terminology and classification proposed by Denk and Grimm (2009), oak pollen grains in the *Quercus* and *Lobatae* sections examined here can be classified as the “(micro)verrucate” type, whereas species of the *Protobalanus* section (*Quercus cedrosensis*, *Q. chrysolepis*, Q. palmeri, *Q. tomentella*, and *Q. vacciniifolia*) predominantly corresponded to the “rod-like masked” type (Figure 16).

**Figure 15.**
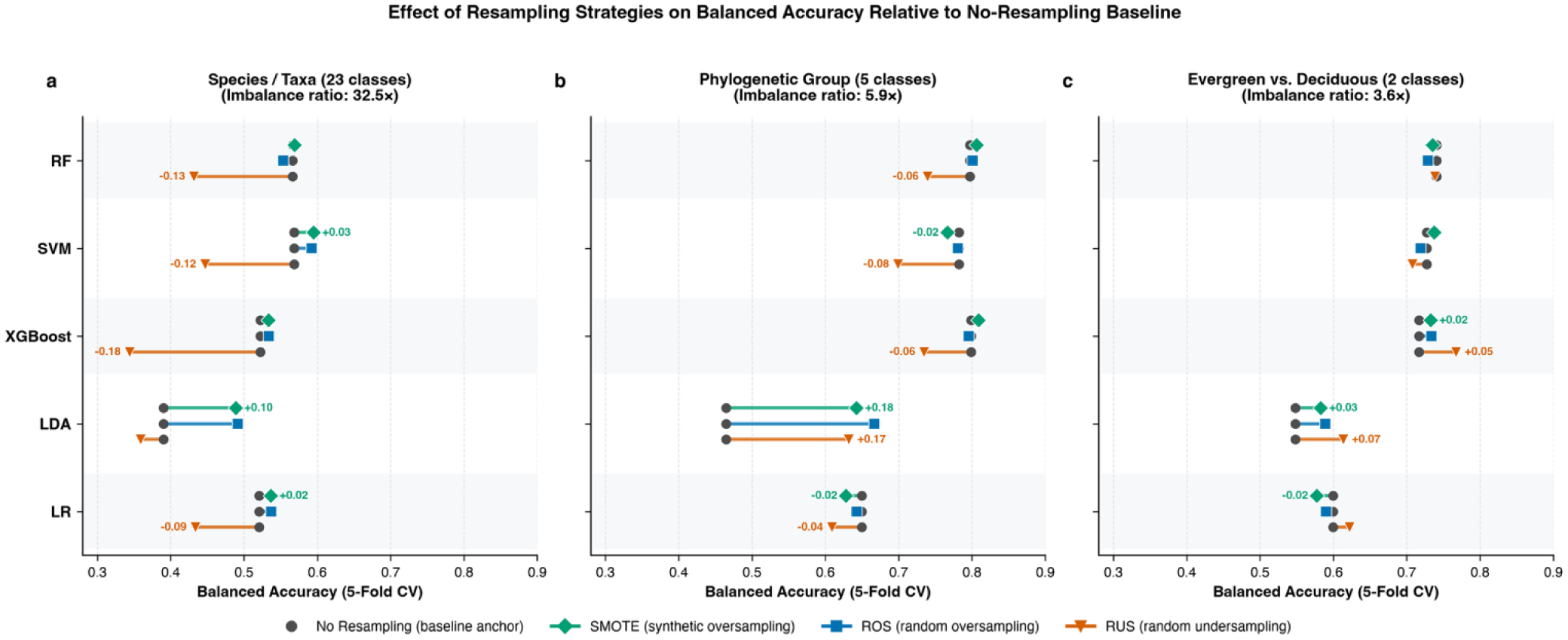
Comparison of balanced accuracy values of resampling strategies, ROS, RUS, and SMOTE in **(a)** 23 species, **(b)** 5 phylogenetic groups, and **(c)** evergreen/deciduous groups models

**Figure 16.**
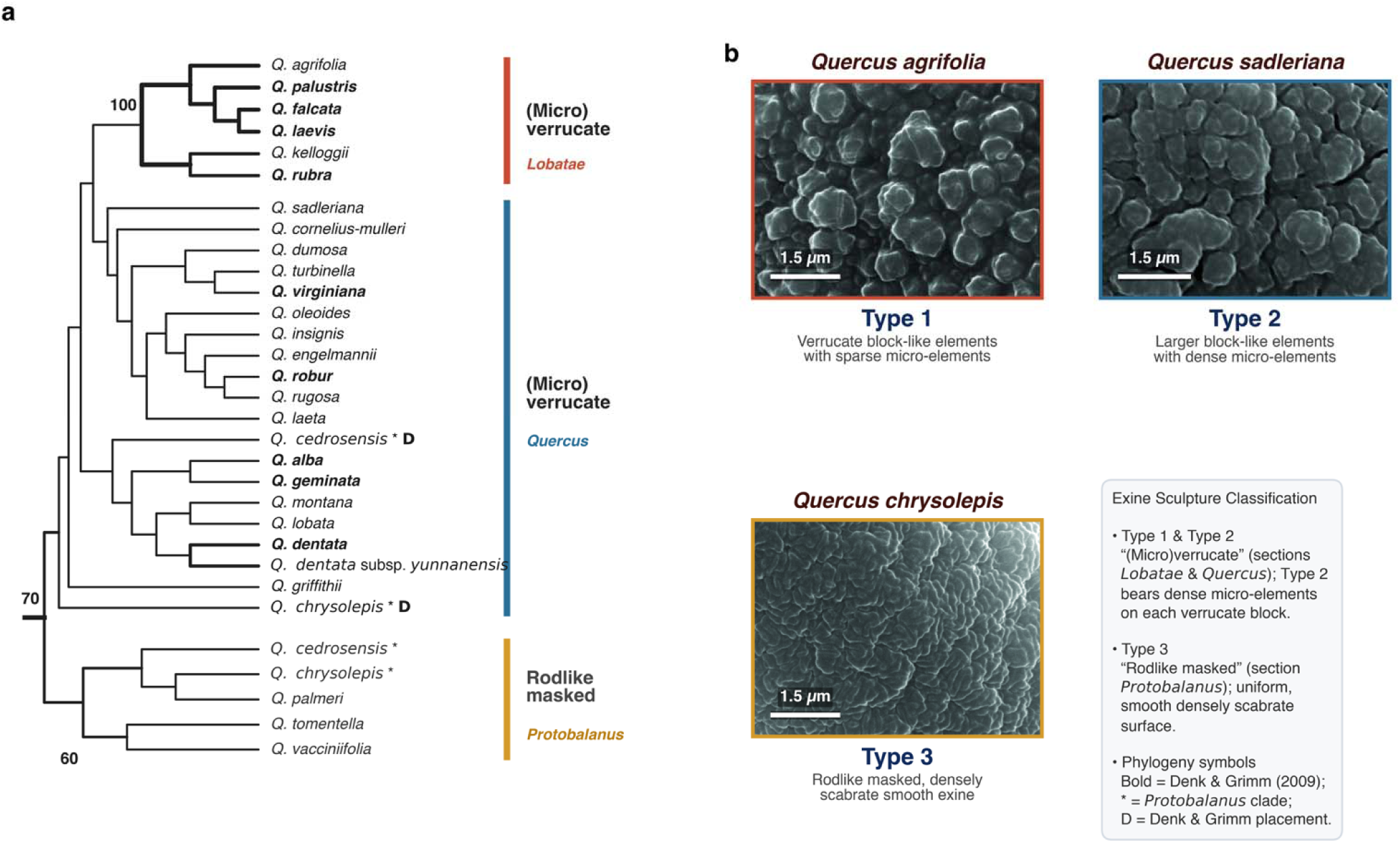
SEM *Quercus* pollen types with phylogeny (Hsiung, unpublished; figure modified from Denk and Grimm, 2009; Manos and Stanford, 2001)

Because of gradual transitions in rod-like masked sculpture, the exine surface ornamentation of the 22 studied *Quercus* taxa could be further subdivided into three morphological types. Type 1 includes *Q. agrifolia*, *Q. cornelius-mulleri*, *Q. dumosa*, *Q. durata*, *Q. engelmannii*, and *Q*. × *macdonaldii* (n = 6). Type 2 includes *Q. kelloggii*, *Q. turbinella*, *Q. pacifica*, *Q. garryana*, *Q. john-tuckeri*, *Q. lobata*, *Q. wislizeni*, *Q. palmeri*, *Q. parvula*, *Q. sadleriana*, *Q. douglasii*, and *Q*. × *alvordiana* (n = 12). Type 3 includes *Q. cedrosensis*, *Q. vaccinifolia*, *Q. chrysolepis*, and *Q. tomentella* (n = 4). Type 1 ornamentation consisted of block-like verrucate elements with sparse micro-elements on their surfaces, whereas Type 2 possessed larger block-like structures with dense micro-elements. Types 1 and 2 both fall within the “(micro) verrucate” category of Denk and Grimm (2009), while Type 3 corresponds to the “rod-like masked” type (Figure 16).

The pollen morphologies of *Chrysolepis chrysophylla* and *Notholithocarpus densiflorus* var. *echinoides* support their closer phylogenetic relationship with each other than with the genus *Quercus*. The high degree of endemism in their geographic distributions provides further evidence for the relictual nature of castaneoid lineages occurring in western North America. The distinct pollen morphologies of these taxa are consistent with their insect-pollination mechanisms, which differ from the wind-pollination strategy of *Quercus*.

### Machine learning classification and prediction

The establishment of machine learning models, including LR, LDA, XGBoost, SVM, and RF, was successfully achieved, with high AUC values observed across classification tasks. However, the presence of rare sample classes limited model performance, resulting in relatively lower accuracy and F1 scores. Model performance varied among algorithms and classification levels, including 23 species, five phylogenetic groups, and three sections. Model performances were various across models and classification groups, 23 species, 5 phylogenetic groups, and 3 sections. Comparisons of the best balanced accuracy (bBA), best AUC (bAUC), and imbalance ratio (IR) demonstrated that SMOTE and ROS moderately alleviated the effects of class imbalance. In contrast, RUS reduced accuracy in all 23-species classification models and in most five-phylogenetic-group classification models. This reduction was likely caused by severe class imbalance, as undersampling removed a substantial amount of majority-class information without sufficiently increasing representation of minority classes. Therefore, RUS may not be suitable when minority classes contain very limited samples.

RUS improved performance for the relatively more balanced evergreen/deciduous classification task but resulted in lower AUC values. When sufficient samples were available within each class, removing some majority-class samples did not substantially reduce informative variation and allowed optimization toward the evaluation metric of interest, such as balanced accuracy, rather than probability ranking performance measured by AUC. The relationship between imbalance severity and best AUC values further indicated that class imbalance, rather than model selection alone, was a major factor contributing to the discrepancy between high AUC values and lower accuracy and F1 scores. AUC evaluates the ranking ability of predicted probabilities across classes, whereas balanced accuracy and F1 scores depend on the selected classification threshold and decision boundaries. This difference explains the observation of high AUC but comparatively lower F1 scores in several model evaluations. Resampling approaches, particularly SMOTE, which generates synthetic minority samples through interpolation rather than simply duplicating or removing observations, shifted decision boundaries and improved minority-class recall to some extent in our models. However, because the dataset contained 23 classes and a maximum imbalance ratio of 32.5, the smallest classes may have contained insufficient representative samples for SMOTE’s *k*-nearest-neighbor interpolation to generate diverse synthetic observations.

These results suggest that SMOTE, ROS, and RUS alone cannot fully resolve severe class imbalance in pollen morphology datasets. Increasing the number of samples, particularly for underrepresented species, or combining minority-class will be necessary in future studies. Overall, the high AUC values combined with moderate accuracy and F1 scores demonstrate the potential of machine learning approaches for species-level classification and prediction of California *Quercus* pollen morphology.

## CONCLUSIONS

Pollen morphology of *Quercus* species in the United States has been relatively understudied. In this study, pollen morphology was investigated using light microscopy (LM) and scanning electron microscopy (SEM) to compare three *Quercus* sections, five phylogenetic groups, and 23 species native to California, with the aim of evaluating morphological differentiation among phylogenetic lineages.

Jarvis et al. (1992) reported that both the polar axis and equatorial diameter of evergreen oak pollen were smaller than those of deciduous oak pollen. However, this pattern was not observed in the present study. Instead, deciduous oak pollen exhibited shorter colpi than evergreen oak pollen. Among the three studied sections, the New World *Quercus* section, *Protobalanus*, exhibited the smallest average pollen size and the lowest morphological variation. This section was distinguished by its smooth exine surface with uniformly dense scabrate ornamentation. The greater similarity in pollen size between the *Quercus* and *Lobatae* sections corresponded with their closer phylogenetic relationship compared with that of *Protobalanus*. Pollen grains of species in the *Quercus* and *Lobatae* sections were classified as the “(micro) verrucate” type, whereas those of the *Protobalanus* section were classified as the “rod-like masked” type. Based on differences in exine ultrastructure, we further recognized three morphological types. Types 1 and 2 correspond to the “(micro) verrucate” category of Denk and Grimm (2009), although Type 2 pollen grains possess additional micro-elements on each “(micro) verrucate” element that are absent in Type 1. Type 3 corresponds to the “rod-like masked” category. Among the examined morphological characters, only pollen length in polar view exhibited a significant phylogenetic signal across the 20 *Quercus* species analyzed. In addition, the distance between two colpi showed a significant phylogenetic signal within the *Lobatae* section, including *Q. agrifolia*, *Q. kelloggii*, *Q. parvula*, and *Q. wislizeni*. Future studies should further investigate exine ultrastructure in greater detail and examine the relationships between pollen morphology and environmental adaptation.

Machine learning models demonstrated the potential for species-level classification and prediction of California *Quercus* pollen morphology. However, severe class imbalance, particularly the presence of species represented by very few samples, limited model performance and reduced classification accuracy. Although high AUC values indicated strong discriminatory ability, further expansion of the sample size, especially for underrepresented species, will be necessary to improve model accuracy, robustness, and generalizability.

## Acknowledgement

Deep appreciations to research support from “the Lawrence R. Heckard Endowment Fund of the Jepson Herbarium” in 2012 to 2014.

## Author contributions

S.H. collected experimental materials and data, analyzed the data, and wrote the paper. C.L. provided ideas and suggestions for the study direction. L.M. helped solve SEM imaging issues and provided comments on SEM image analyses. P.P. gave suggestions of the usage of Mano’s phylogeny.

